# The Universal Gearbox: Discrete Translational Efficiency Tiers Predict Protein Expression Across All Domains of Life

**DOI:** 10.64898/2026.12.10.772997

**Authors:** Derek L. Thompson, William C. Ray

## Abstract

Existing translation-efficiency models rely on static genomic proxies, including curated reference genes, tRNA gene counts, and fixed wobble rules, limiting predictive accuracy even within training species. We invert this paradigm with the codon-based Protein Expression Index (cPEI), learning 61 codon efficiency weights directly from mass-spectrometry protein abundances across 860,141 genes in 347 species. Without a priori assumptions or tRNA data, cPEI outperforms legacy metrics across all three domains of life (reaching ρ = 0.500 in humans where earlier indices fail) while recovering known ribosomal decoding thermodynamics. Learned weights correlate weakly with genomic tRNA counts across 8,490 genomes (ρ = 0.168 ± 0.083), capturing decoding constraints invisible to gene-count proxies. Across Bacteria, Archaea, Fungi, Plants, and Metazoa, codon assignments shift with tRNA wobble modifications and anticodon repertoires, yet all five clades trace one asymmetric curve separating gradual fast-codon tuning from steep slow-tail braking. Compressing these weights into a ten-tier “Universal Gearbox” preserves 99.6% of proteome accuracy while concentrating 55.8% of log-scale slowdown in the final three steps. This ten-tier cPEI model resolves 88.6% of isoacceptor families and correlates inversely with yeast ribosome A-site dwell times (ρ = −0.470, p = 1.3 × 10−4), grounding proteome-derived weights in physical kinetics.

**GRAPHICAL ABSTRACT:** 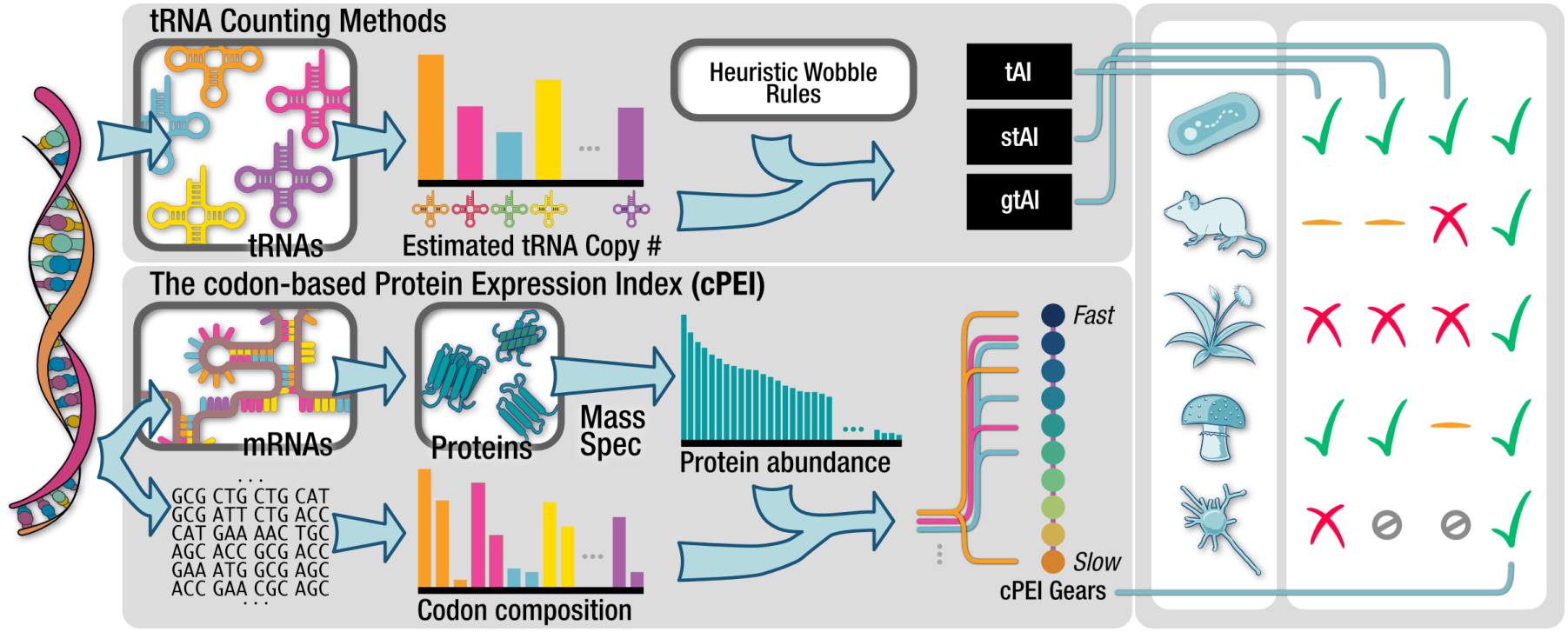

## INTRODUCTION

Translational efficiency, governed by the speed and accuracy with which an mRNA is decoded by the ribosome, is a fundamental bottleneck in protein biogenesis (1). While sequence context in the 5’ untranslated region and local mRNA secondary structure constrain the rate of translation initiation (2, 3), the sequence of codons within the open reading frame dictates elongation speed. These local elongation rates, in turn, directly shape co-translational protein folding, transcript stability, and steady-state protein abundance (4–7). Across evolutionary time, the interplay of mutation, drift, and translational selection produces codon usage bias, the non-uniform usage of synonymous codons observed most prominently in highly expressed genes (4, 5, 8). Quantifying the kinetic contribution of each codon is therefore critical for predicting gene expression, engineering heterologous proteins, and interpreting synonymous disease variants (4, 9). However, accurately mapping genomic codon composition to the physical constraints of the translation apparatus across diverse lineages remains a central challenge in computational biology.

### 1.1 History of Codon Indices

The foundational observation that synonymous codon usage correlates with gene expression levels was established by Ikemura (10, 11), who demonstrated in *Escherichia coli* and *Saccharomyces cerevisiae* that highly expressed genes preferentially use codons matched by abundant tRNAs. To formalize this relationship into a single gene-level score, Sharp and Li introduced the Codon Adaptation Index (CAI) (12), which estimates codon optimality from the sequence bias of a hand-curated set of highly expressed reference genes. While effective in some model organisms, CAI’s performance depends entirely on the subjective choice of reference set, and its construction is inherently circular: predicting gene expression requires *a priori* knowledge of which genes are already highly expressed in each new species. Although widely applied to predict protein expression across organisms, CAI normalizes codon weights separately within each amino acid (max = 1.0) to capture relative synonymous sequence bias rather than global 61-codon expression efficiency, and its sequence-derived weights are confounded in mammals by regional GC content and CpG isochore structure (13).

The tRNA Adaptation Index (tAI) (14) addressed this circularity by modeling the decoding machinery directly from the genome. Building on Crick’s wobble hypothesis (15), tAI weights each codon by the genomic copy number of its cognate and near-cognate tRNAs while applying empirical penalties (*s*-values) to non-Watson-Crick pairings at the third codon position. However, this approach replaces the need for prior expression data with an equally strict requirement for a fully assembled genome and a complete and correct computational annotation of every tRNA locus. Because the original tAI relied on fixed wobble penalties calibrated only in yeast, later extensions such as the species-specific tAI (stAI) (16) and the genetic-algorithm-optimized tAI (gtAI) (17) tuned these *s*-values to match each organism’s codon usage bias. Despite these improvements, every model in the tAI lineage remains structurally chained to the same core assumption: that translation efficiency can be inferred from static genomic tRNA copy numbers and predefined wobble geometry. Mechanistic population-genetics frameworks such as ROC-SEMPPR similarly separate mutation bias from translational selection using coding sequences alone, yet must still be fitted individually per species without deriving a shared cross-kingdom efficiency scale (18).

### 1.2 The Limitations

This reliance on tRNA gene copy numbers as the primary proxy for decoding efficiency is now known to introduce systematic errors at multiple levels (19–23):

**1. Annotation False Positives and Asymmetric Filtering.** Field-standard tRNA annotation tools struggle to differentiate true functional tRNA genes from tRNA-derived short interspersed nuclear element (SINE) retrotransposons and pseudogenes (19, 24). Stricter thresholds are aggressively enforced against high-copy families, artificially compressing the true dynamic range of the tRNA pool and distorting kinetic weights.
**2. Assembly Bias.** Incomplete genome assemblies systematically undercount true tRNA loci, confounding cross-species comparisons based on gene copy number with sequencing quality (25, 26).
**3. A Static Proxy for a Dynamic Pool.** Cellular tRNA pools are highly dynamic, regulated by tissue-specific transcription, aminoacylation rates, and post-transcriptional modifications that decouple copy number from functional tRNA activity (20–23, 27). Epigenomic profiling and tRNA-seq demonstrate that ∼25% of high-confidence mammalian tRNA genes are constitutively silent across tissues and that expanded anticodon copy numbers are anti-correlated with individual gene transcription (19, 25, 28). Using gene copy number in this way requires the assumption that every gene is used everywhere and that the decoding pool remains identical across all physiological states.
**4. Eukaryotic Wobble Bias.** The wobble rules encoded in classical models derive primarily from model eukaryotes (14). Forcing these predefined constraints onto prokaryotic, archaeal, or plant architectures restricts the optimization space and prevents the discovery of domain-specific kinetic signatures (29, 30).

Furthermore, optimizing parameters on a per-species basis creates a circular dependency: such species-tuned models can only be applied to organisms where large-scale expression data already exists, reducing them to organism-specific regression analyses rather than universally predictive tools (31, 32). More recently, deep-learning codon language models such as CaLM, CodonBERT, and SynCodonLM have bypassed hand-crafted tRNA rules altogether, yet they rely on massive sequence pretraining, task-specific fine-tuning, and high-dimensional embeddings rather than yielding an explicit, transferable codon-efficiency scale (33–35).

### 1.3 The Innovation

To address these limitations, we developed the codon-based Protein Expression Index (cPEI). The cPEI inverts the historical training paradigm: rather than training on sequence bias and verifying on protein abundance, cPEI learns 61 codon efficiency weights directly from intensity-based absolute quantification (iBAQ) mass-spectrometry protein abundance using differential evolution (DE) — no tRNA assumptions, no wobble rules, no reference gene sets. Trained across 347 species in five evolutionary clades, the resulting weights implicitly capture the net kinetic consequences of lineage-specific decoding dynamics. When benchmarked across eight widely studied model organisms spanning bacteria, fungi, animals, and plants (10–12, 14, 16, 17), the improvement is immediate and comprehensive (**Table 1**).

**Table 1.**
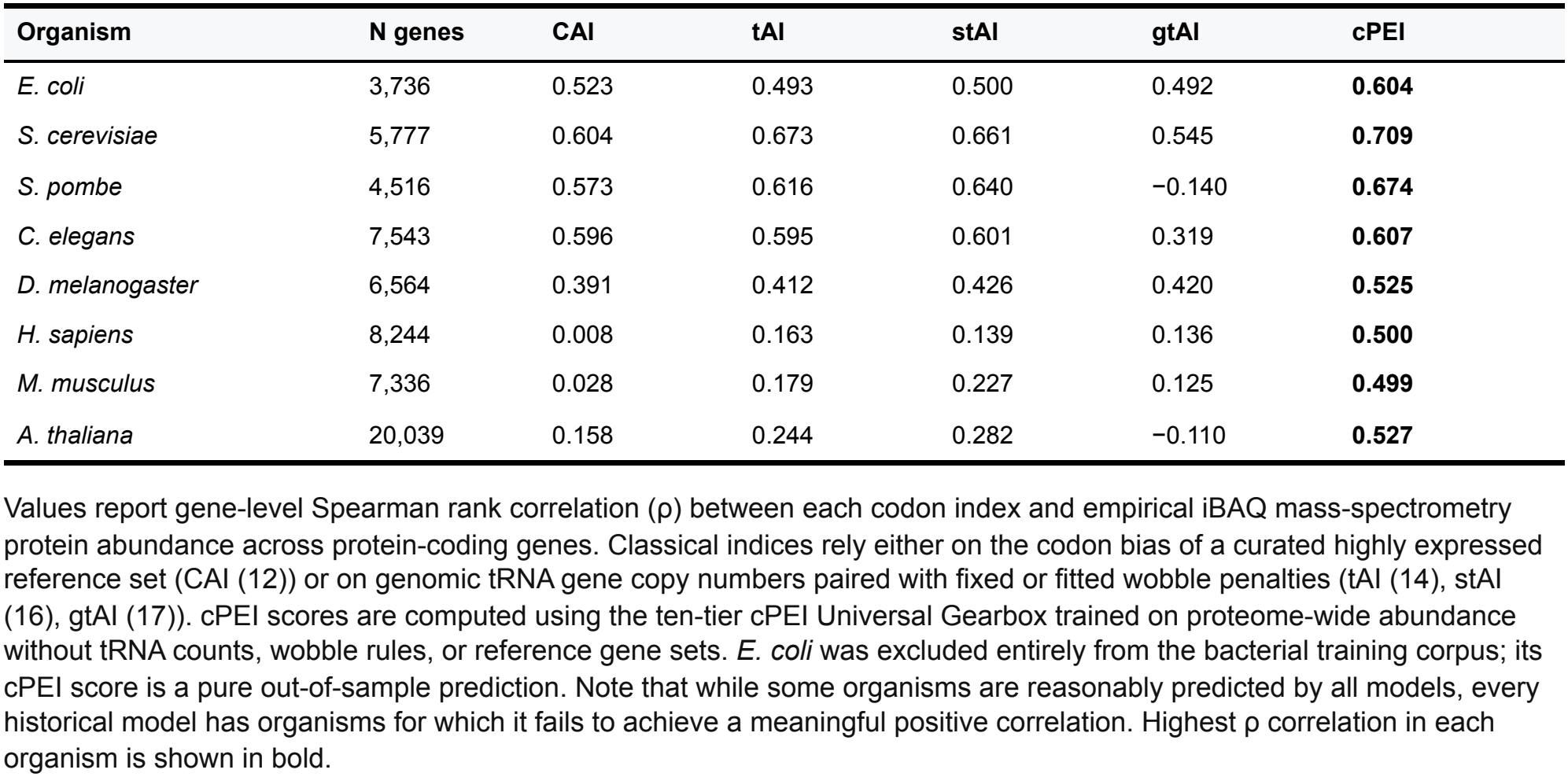
cPEI vs Legacy Indices — Spearman ρ Against Protein Abundance.

The gains are largest where classical indices fail most severely: complex eukaryotes, including mammals and plants—organisms of great biomedical and agricultural importance. By learning from the full dynamic range of protein expression rather than a curated subset of highly expressed genes, cPEI captures codon efficiency signals that are invisible to reference-set-dependent metrics. Moreover, we show below that across all five evolutionary kingdoms, these independently learned codon efficiencies fall onto one conserved efficiency curve that reduces cleanly into a shared ten-tier “Universal Gearbox” (hereafter the ten-tier cPEI model) whose clade-specific assignments recover the enzymatic hierarchy of tRNA decoding.

## MATERIALS AND METHODS

### 2.1 Proteomic Data Processing and Curation

The training set encompassed 860,141 matched, non-redundant gene–abundance pairs spanning 347 curated organisms. Quantitative iBAQ protein abundances were drawn from PaxDB v4.0/v5.0 (36, 37), supplemented with uniformly MaxQuant-reprocessed PRIDE mass-spectrometry datasets for prokaryotes (38) and published plant proteomic compendia (39), and paired with coding sequences (CDS) from NCBI RefSeq (40). Candidate datasets were screened during curation to remove contaminated, misannotated, or poorly mapped proteomes, processed via measurement-indexed deduplication and 1:1 CDS matching, and filtered to a minimum depth of ≥300 quantified proteins per species. The resulting 347-species training corpus spans all three domains of life at high proteome coverage, averaging 2,479 pairs per organism.

Five evolutionary clades were trained independently. The Bacteria clade comprised 622,253 matched gene-abundance pairs across 300 species and formed the bulk of the training corpus. *E. coli*, as the single most-studied organism in codon usage literature and the species on which CAI was originally constructed, was excluded entirely from the bacterial training corpus to eliminate the circularity inherent in training and validating on the same model organism. The Archaea clade comprised 15,892 pairs across 16 species. For eukaryotes, the Fungi clade comprised 28,738 pairs across 7 species, the Metazoa clade 71,097 pairs across 10 species spanning vertebrate and invertebrate diversity, and the Plants clade 122,161 pairs across 14 photosynthetic eukaryotes (13 Viridiplantae spanning eudicots, monocots, a bryophyte, and a chlorophyte, plus one haptophyte, *Emiliania huxleyi*). Full organism lists are provided in the Supplementary Data.

While prokaryotes lack splice isoforms and match 1:1 by locus, in eukaryotes (Fungi, Metazoa, and Plants), alternatively spliced transcripts frequently map to the same gene and would overweight multi-isoform families if each were scored separately. We linked each PaxDB protein abundance record (36, 37) to RefSeq coding sequences via annotation cross-references, STRING peptide maps (41), and ≥98% sequence identity matching. Whenever multiple isoforms mapped to the same abundance entry, we retained only the single longest coding sequence, consistent with PaxDB’s gene-centric reporting and evidence that most expressed genes produce one dominant isoform (42, 43). Across the 10 Metazoan proteomes, selecting the longest, shortest, or exact protein-ID isoform yielded nearly identical correlations with protein abundance (mean ρ = 0.514, 0.503, and 0.515), whereas retaining all splice isoforms dropped correlation to ρ = 0.465 (Supplementary Data S1, Table S1).

### 2.2 The cPEI Algorithm

The cPEI pipeline (**Figure 1**) proceeds in five stages. The approach was first validated on a bacterial-only corpus, where a locked 149/151 forward–reverse holdout design stratified by phylum confirmed robust out-of-sample generalization across pilot 61-parameter as well as K = 7, K = 10, and K = 12 models before the pipeline was expanded with uniform optimization settings to all five clades for multi-seed consensus learning and global unpinned K = 6–14 evaluation (Supplementary Data S2).

**Figure 1.**
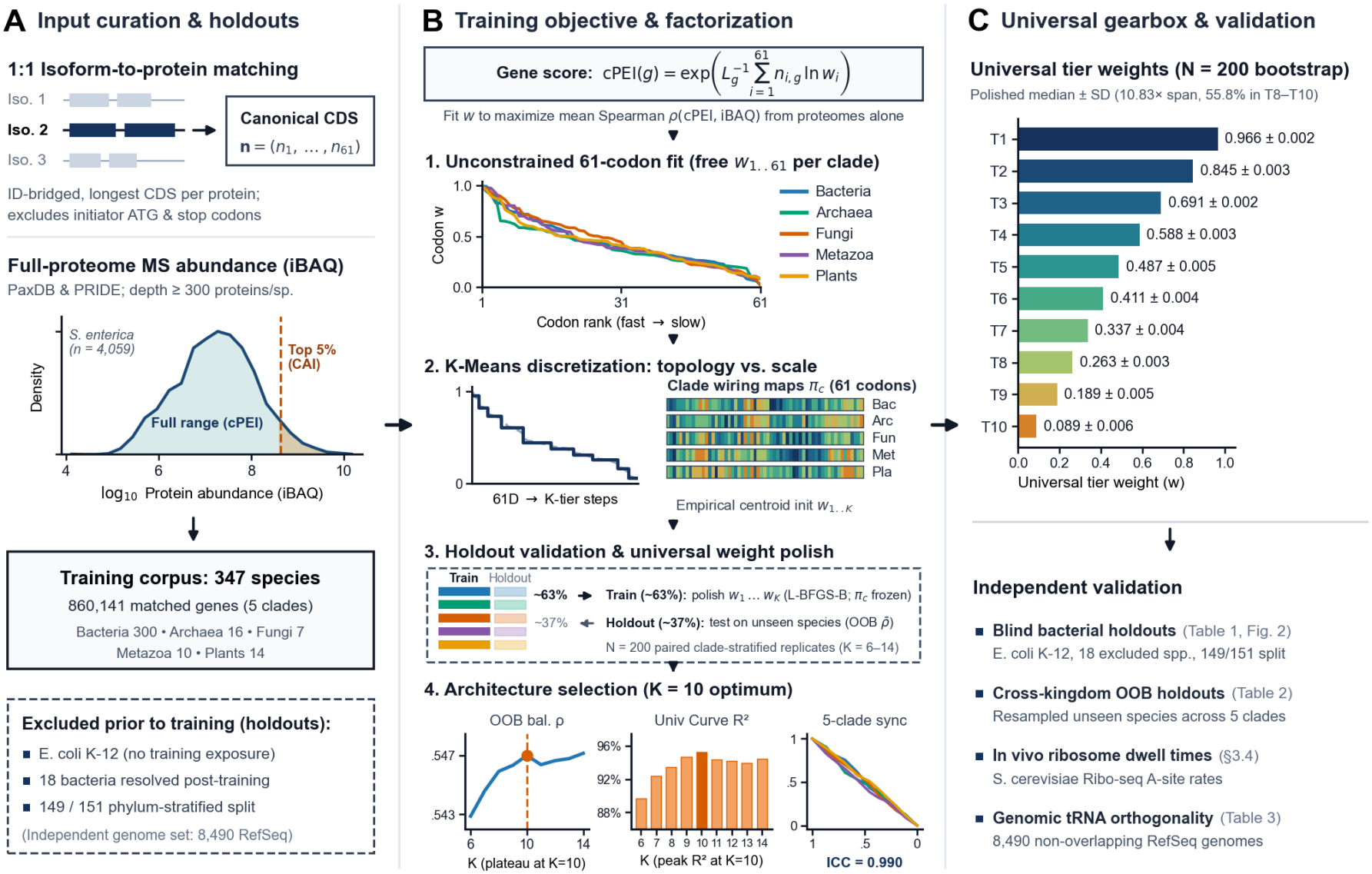
The cPEI Pipeline and Ten-Tier Universal Gearbox. Schematic overview of the cPEI curation, factorization, and validation workflow. (A) Input curation and pre-training holdouts: multi-tier identifier bridging selects the single longest annotated CDS per unique PaxDB protein record (excluding initiator AUG and stop codons) paired against full-proteome mass-spectrometry abundance (PaxDB/PRIDE iBAQ, ≥300 proteins per species; illustrated with deduplicated *Salmonella enterica* data, *n* = 4,059, contrasting full-proteome cPEI against the top 5% CAI reference window) to yield 860,141 matched gene–protein pairs across 347 species, while permanently quarantining *Escherichia coli* K-12, 18 bacterial species whose genome assemblies were resolved post-training, and the 149/151 phylum-stratified holdout split (plus 8,490 independent RefSeq genomes for tRNA orthogonality testing). (B) Training objective and factorization: maximizing gene-level Spearman ρ(cPEI, iBAQ) without tRNA count inputs via (1) unconstrained 61-codon consensus fits across M = 10 DE seeds per clade, (2) K-Means discretization separating clade-specific codon-to-tier wiring maps (π_c_) from empirical centroid initializations (*w*_1..K_), (3) holdout validation and universal weight polishing across *N* = 200 paired clade-stratified bootstrap replicates (polishing shared *w*_1..K_ on ≈63% in-bag training species via L-BFGS-B with π_c_ frozen and testing OOB clade-balanced ρ on ≈37% unseen holdout species across K = 6–14), and (4) K = 10 model selection achieving 99.6% of unconstrained 61-codon accuracy, 0% bootstrap overlap defects, peak Universal Curve *R*^2^ (95.3%), and 5-clade centroid synchronization (ICC = 0.990). (C) The polished K = 10 Universal Gearbox tier weights (median ± SD from *N* = 200 bootstrap replicates, 0.966 ± 0.002 down to 0.089 ± 0.006; 10.83× span, 55.8% of log penalty in the final three steps (T7→T10)) evaluated across independent validation arms.

**Step 1: Unconstrained 61-parameter consensus optimization.** For each of the five clades independently, ten independent *de novo* runs of a DE optimizer (scipy.optimize.differential_evolution, bounds [0.01, 1.0] across all 61 sense codons, random seeds 42–51, uniform convergence tol = 10^−4^, maxiter = 500, popsize = 20) maximized the mean Spearman rank correlation (ρ) between gene-level cPEI scores and empirical iBAQ protein abundances across all species in the clade simultaneously, explicitly retaining low-abundance proteins without expression filters to capture the full kinetic dynamic range. Combining the M = 10 seeds via their log-space geometric mean, *w̄* = exp((1/M) ∑ ln *w*^(m)^), yielded the canonical 61-codon efficiency vector for each clade while suppressing single-seed optimizer noise. To verify generalization in the four smaller clades (Plants, Metazoa, Fungi, Archaea; N = 47 species total), we additionally ran strict *N* − 1 Leave-One-Out (LOO) retrains from scratch (seed 42, tol = 10^−4^, *de novo*) holding out each organism completely.

**Step 2: Dimensionality scanning and clade-specific wiring.** Across K=2 through K=20, each clade independently clustered its 61-parameter weight vector into *K* discrete efficiency tiers via one-dimensional K-Means clustering (n_init=20, random_state=42). Clusters were ordered strictly descending by centroid value (Tier 1 = highest efficiency, Tier K = lowest efficiency), defining a frozen clade-specific codon-to-tier wiring map *π_c_*:{1, …, 61}→{1, …, *K*}, while the unweighted five-kingdom mean of those centroids provided an empirical, unpinned initialization for each *K*.

**Step 3: Unpinned bootstrap L-BFGS-B polishing.** Across candidate architectures K=6 through K=14, an identical paired set of N=200 stratified bootstrap replicates was generated by resampling species within each clade with replacement (retaining ∼63.2% unique in-bag species for training and leaving ∼36.8% unsampled out-of-bag species as held-out test sets). Within each replicate, all K shared tier weights w = (w₁, …, w_K) were initialized from the empirical cross-kingdom centroid means and simultaneously optimized freely within [0.001, 1.0] (with Tier 1 unpinned) via L-BFGS-B optimization (scipy.optimize.minimize), maximizing the clade-balanced mean Spearman ρ across all five clades under each clade’s frozen codon-to-tier wiring map.

**Step 4: Out-of-sample validation and weight aggregation.** Within each paired bootstrap replicate, the unpinned universal weight vector was evaluated against the held-out species (≈36.8% out-of-bag per replicate) to compute out-of-sample clade-balanced Spearman ρ and log_10_ Pearson *r* values (weighting all five clades equally). Across all 200 replicates, the polished weight vectors were aggregated via the median (with bootstrap mean ± SD intervals and five-clade biological dispersion across centroids) to define the canonical universal tier weights.

**Step 5: Curve fidelity, structural stability, and multi-criterion selection.** Candidate architectures K = 6– 14 were compared across these paired resamples (yielding 25,316 out-of-bag species evaluations at K = 10) by out-of-sample clade-balanced accuracy, adjacent-tier overlap rate and standardized separation (Min Cohen’s *d*), universal-curve log-scale RMSE and maximum per-codon weight shift across all 305 clade– codon observations, isoacceptor completeness, and cross-kingdom concordance (§2.4; **Table 4**; Supplementary Tables S8b–S8d), uniquely identifying K = 10 as the optimal categorical architecture.

### Gene-level cPEI scoring

For any gene *g* of length L_g_ sense codons (excluding the initiator codon and stop codon), the cPEI score is the geometric mean of its assigned codon weights:

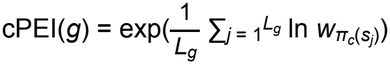

where sj is the sense codon at position j in gene g, πc(sj) ∈ {1,…,K} is its clade-specific tier assignment in clade c, and wπc(sj) is the universal tier weight. Because cPEI is computed as a geometric mean across codons, multiplying or dividing all universal tier weights by any positive constant leaves every gene’s rank order strictly unchanged (Spearman ρ = 1.0000); throughout this work we therefore report the single canonical unpinned polished tier weights directly (0.966 down to 0.089).

### Cross-kingdom curve comparison and shape validation

Because independent kinetic analyses— including the inverse correlation between cPEI tier weights and yeast ribosome A-site dwell times (§3.4) and the recovery of wobble-decoding hierarchies (§3.5)—indicate that these efficiency tiers stratify codons along an axis of translational speed, we refer to higher- and lower-efficiency tiers below as faster and slower codons, respectively (with mechanistic caveats discussed in §4.5). To characterize the overall shape of each kingdom’s efficiency curve regardless of which codons occupy each rank, each kingdom’s 61 unconstrained codon weights were sorted from highest to lowest efficiency (fastest to slowest) and evaluated using polynomial fits against natural inter-kingdom variation (Supplementary Data S7.2). To confirm that the bottom-heavy K = 10 bottleneck profile arises from proteome selection rather than bounding or sorting constraints, we tested the empirical tier weights against (i) naive evenly spaced weights (both equal linear and equal percentage steps) across K = 3–16, (ii) 150,000 Monte Carlo null controls evaluated by clade-balanced ρ (randomly generated decreasing curves and shuffled codon maps; Supplementary Table S7a), and (iii) 20 clade-balanced blind global optimizations on a logarithmic weight scale (Supplementary Data S7.1, Figure S7A).

### 2.3 Baseline Index Computation and tRNA Copy Number Curation

#### tRNA Gene Annotation and Copy Number Curation

While cPEI uses no tRNA data at any stage, genomic tRNA gene complements were independently annotated to compute classical tRNA-dependent baselines (tAI, stAI, gtAI) and to test orthogonality between cPEI weights and genomic tRNA copy numbers (§3.2.1). Each genome was scanned using tRNAscan-SE 2.0 (19) with domain-appropriate search modes (-B for bacteria lacking introns, -A for archaea with non-canonical introns, and -E for eukaryotes requiring pseudogene and SINE retrotransposon filtering), retaining predictions with Infernal covariance model bitscores ≥ 50.0 (44) and excluding pseudogenes and undetermined anticodons (Supplementary Data S3). Prokaryotic genomes (Bacteria and Archaea), which lack tRNA-derived SINE repeats, were evaluated using raw uncapped copy numbers (19). In contrast, eukaryotic per-anticodon counts (Fungi, Metazoa, and Plants) were curated with a static hard cap of 40 copies—matching the tRNAscan-SE 2.0 EukHighConfidenceFilter ceiling in GtRNAdb (19, 25)—because young tRNA-derived SINE retrotransposons survive standard 50-bit filters and inflate counts into the hundreds or thousands even though extra copies in hyper-expanded families are predominantly silent or processed into tRNA fragments (19, 24, 25, 28). Capping robustness was verified against dynamic interquartile-range capping (max(15, *Q*_3_ + 3·IQR)) and a Michaelis–Menten saturation transform (*v*_i_ = tGCN_i_ / (*K*_m_ + tGCN_i_); 45) (Supplementary Data S4).

#### Annotated Genome Cohorts

This identical tRNAscan-SE 2.0 annotation and curation pipeline was applied to two distinct genome sets. First, to evaluate tRNA-dependent baselines and in-sample tRNA correlations (Tables 1–3; Figure 2 and Supplementary Figure S2), we annotated the 347 proteomics training species together with the 19 permanently held-out bacterial species (*E. coli* K-12 and 18 bacterial species whose genome assemblies failed initial automated linking and were resolved post-training). Second, to construct a strictly out-of-sample cross-domain cohort for orthogonality testing (§3.2.1, Table 3), 8,801 reference and representative genomes (7,026 bacteria, 436 archaea, and 1,339 eukaryotes) were retrieved from NCBI RefSeq (40) and scanned with the same pipeline (Supplementary Data S3). Removing 255 assemblies overlapping the 347-species training corpus and 54 unicellular protists outside the five modeled cPEI clades, and 2 failed QC entries yielded 8,490 strictly unseen, quality-filtered genomes across the five kingdoms (6,826 Bacteria, 420 Archaea, 127 Fungi, 969 Metazoa, and 148 Plants; full RefSeq accession manifest in Supplementary Data).

**Table 2.** Per-Clade Average Spearman ρ and log_10_ Pearson *r* Against Protein Abundance (347 Species, N=200 Holdout Evaluation)

| **Clade** | **N species** | **N genes** | **cPEI (ρ)** | **cPEI (*r*)** | **CAI (ρ)** | **CAI (*r*)** | **tAI (ρ)** | **tAI (*r*)** |
|---|---|---|---|---|---|---|---|---|
| Bacteria | 300 | 622,253 | **0.585 ± 0.061** | **0.604 ± 0.057** | 0.470 | 0.463 | 0.351 | 0.347 |
| Archaea | 16 | 15,892 | **0.515 ± 0.097** | **0.511 ± 0.096** | 0.339 | 0.323 | 0.171 | 0.177 |
| Fungi | 7 | 28,738 | **0.665 ± 0.060** | **0.683 ± 0.063** | 0.609 | 0.643 | 0.641 | 0.663 |
| Metazoa | 10 | 71,097 | **0.514 ± 0.033** | **0.519 ± 0.035** | 0.137 | 0.153 | 0.216 | 0.229 |
| Plants | 14 | 122,161 | **0.454 ± 0.081** | **0.462 ± 0.078** | 0.189 | 0.189 | 0.298 | 0.304 |
| **Clade-Balanced Mean** | **347** | **860,141** | **0.547 ± 0.066** | **0.556 ± 0.066** | **0.349** | **0.354** | **0.335** | **0.344** |

Values report the clade-averaged Spearman rank correlation (ρ) and Pearson linear correlation (r) against empirical iBAQ protein abundance across 347 species and 860,141 protein-coding genes. For cPEI, values represent out-of-sample performance (mean ± SD) evaluated on held-out species across N=200 clade-stratified bootstrap replicates (25,316 total held-out species evaluations). CAI (12) is computed per species using the top 5% most abundant proteins as the reference set, and tAI (14) is computed from species-specific tRNAscan-SE 2.0 gene copy numbers using standard dos Reis wobble penalties (§2.3). The bottom row reports the unweighted mean across all five clades. Highest correlations in each row are shown in bold.

**Table 3.**
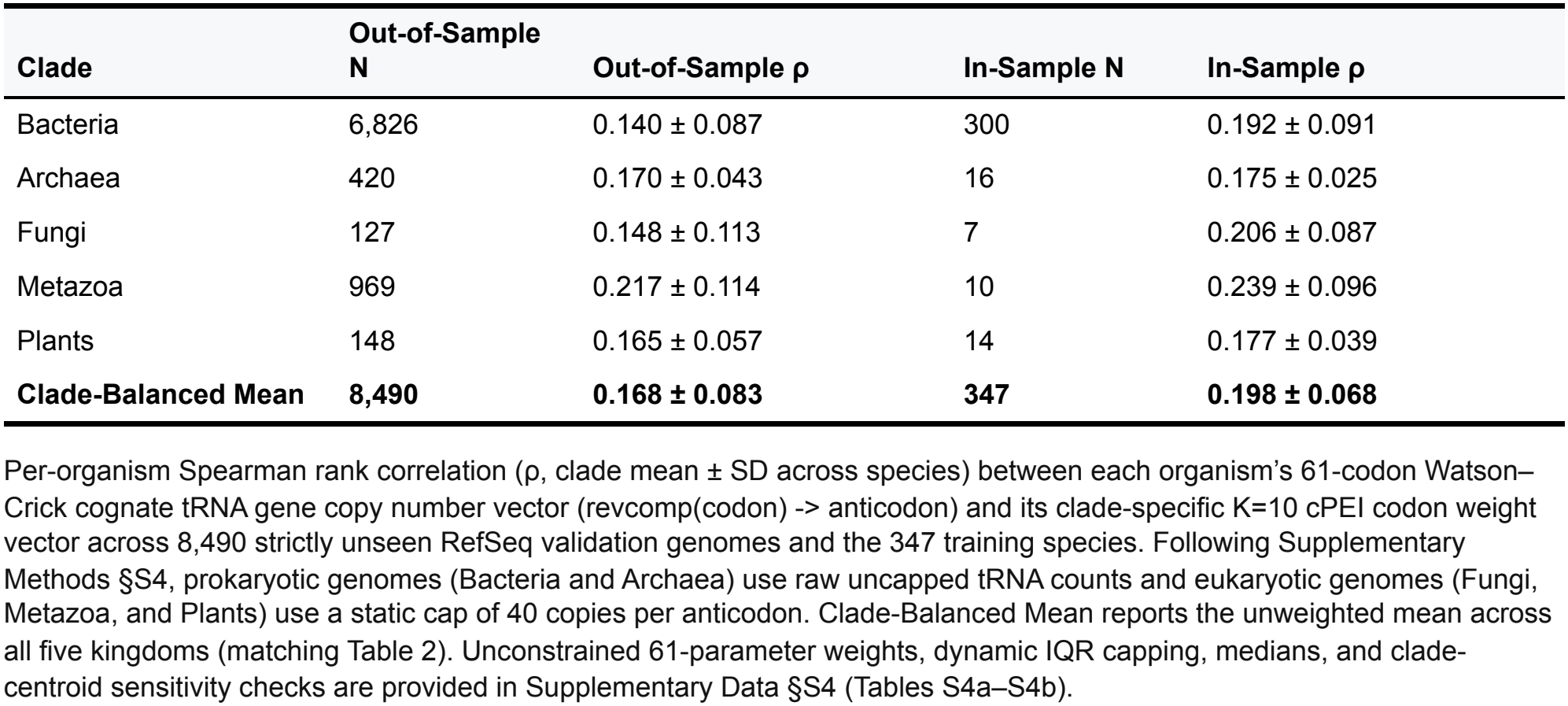
Per-organism cognate tRNA gene copy number compared to clade-specific cPEI weights.

| **Clade** | **Out-of-Sample N** | **Out-of-Sample ρ** | **In-Sample N** | **In-Sample ρ** |
|---|---|---|---|---|
| Bacteria | 6,826 | 0.140 ± 0.087 | 300 | 0.192 ± 0.091 |
| Archaea | 420 | 0.170 ± 0.043 | 16 | 0.175 ± 0.025 |
| Fungi | 127 | 0.148 ± 0.113 | 7 | 0.206 ± 0.087 |
| Metazoa | 969 | 0.217 ± 0.114 | 10 | 0.239 ± 0.096 |
| Plants | 148 | 0.165 ± 0.057 | 14 | 0.177 ± 0.039 |
| **Clade-Balanced Mean** | **8,490** | **0.168 ± 0.083** | **347** | **0.198 ± 0.068** |

Per-organism Spearman rank correlation (ρ, clade mean ± SD across species) between each organism’s 61-codon Watson–Crick cognate tRNA gene copy number vector (revcomp(codon) -> anticodon) and its clade-specific K=10 cPEI codon weight vector across 8,490 strictly unseen RefSeq validation genomes and the 347 training species. Following Supplementary Methods §S4, prokaryotic genomes (Bacteria and Archaea) use raw uncapped tRNA counts and eukaryotic genomes (Fungi, Metazoa, and Plants) use a static cap of 40 copies per anticodon. Clade-Balanced Mean reports the unweighted mean across all five kingdoms (matching Table 2). Unconstrained 61-parameter weights, dynamic IQR capping, medians, and clade-centroid sensitivity checks are provided in Supplementary Data §S4 (Tables S4a–S4b).

**Figure 2.**
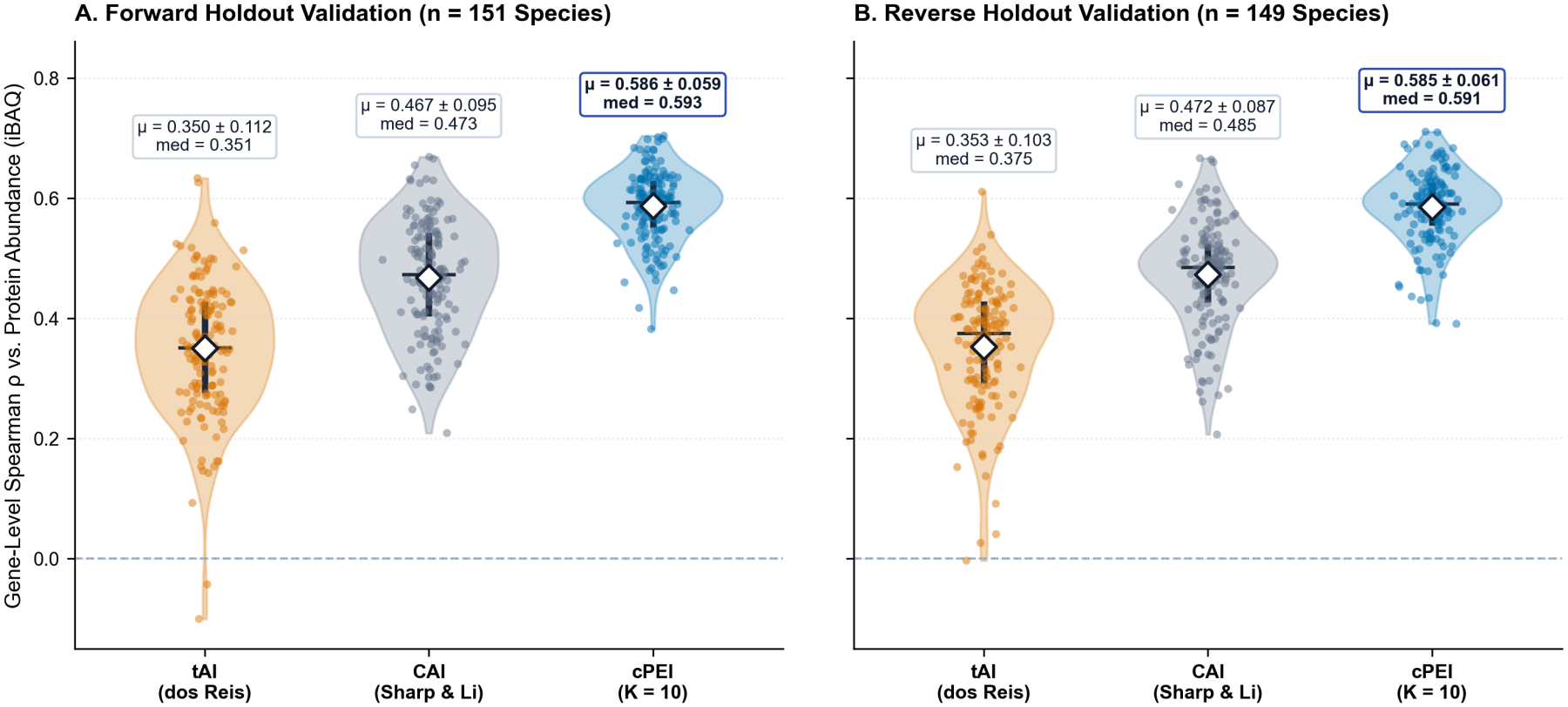
Forward–Reverse Bacterial Holdout Validation. Per-species Spearman rank correlations (ρ against empirical iBAQ protein abundance) across complementary phylum-stratified partitions of the 300-species bacterial corpus (§2.2). (A) Forward holdout (*n* = 151 species): models trained strictly on the 149-species partition and evaluated on the complementary 151-species partition; canonical cPEI (K=10) achieves a mean ρ = 0.586 ± 0.059 (median 0.593), outperforming CAI (ρ = 0.467 ± 0.095) on 151 of 151 species (100.0%) and tAI (ρ = 0.350 ± 0.112) on 151 of 151 species (100.0%). (B) Reciprocal reverse holdout (*n* = 149 species): trained on the 151-species partition and evaluated on the complementary 149-species partition; cPEI (K=10) achieves a mean ρ = 0.585 ± 0.061 (median 0.591), outperforming CAI (0.472 ± 0.087) on 146 of 149 species (98.0%) and tAI (0.353 ± 0.103) on 148 of 149 species (99.3%). Violin plots show full per-species distributions with white diamonds indicating means; K=7 and K=12 comparisons appear in Supplementary Tables S2a–S2b, and the *n* = 18 blind bacterial holdouts appear in Supplementary Figure S2.

#### Legacy Baseline Indices

To ensure fair head-to-head benchmarking, all legacy indices—CAI (12), dos Reis tAI (14), Sabi & Tuller stAI (16), and Anwar gtAI (17)—were evaluated on the same deduplicated gene sets as cPEI. CAI weights were computed from the relative synonymous codon usage (RSCU) of the top 5% most abundant proteins in each species across all benchmarks (Tables 1–2 and bacterial holdouts), while tAI, stAI, and gtAI used the curated tRNA complements described above. Full mathematical specifications for all baseline indices and capping validations are provided in Supplementary Data S4–S5.

### 2.4 Performance Metrics and *K*-Selection Criteria

The primary performance metric was Spearman rank correlation (ρ) between rank-ordered gene-level codon index scores and empirical iBAQ protein abundance ranks, evaluated alongside Pearson linear correlation (r) on log₁₀-transformed scores and log₁₀-transformed iBAQ abundances. Selection of the canonical tier count K proceeded through quantitative curve fidelity, structural stability, and cross-kingdom agreement criteria:

#### Curve fidelity, tier separation, and bootstrap structural stability

Across *K* = 6 through *K* = 14 (*N* = 200 paired bootstrap replicates per *K*), we evaluated out-of-bag proteome prediction accuracy (clade-balanced Spearman ρ; log_10_ Pearson *r* archived in Supplementary Table S8b) alongside two interpretable model-selection criteria. First, **Overlap (%)** measures the fraction of the 200 resamples in which any adjacent universal tiers touch or invert, paired with \**Min Cohen’s* d\***—the smallest standardized mean separation between adjacent tier weight distributions across replicates (tightest raw boundary margins are archived in Supplementary Table S8b). Second,** RMSE* *measures the log-scale root-mean-square error between the shared universal* K*-tier curve and the five kingdoms’ empirical centroid log-weights, paired with Max Shift—the largest single codon weight displacement across all 305 clade–codon assignments (universal-curve* R*^2^ is archived in Supplementary Table S8b).

#### Cross-clade universality

To test whether the five independently trained clades converge on the same relative tier curve across K=6–14, we treated each clade’s min-max-rescaled K-Means centroid vector as an independent rater scoring the K tiers and computed five inter-rater agreement and dispersion metrics: (1) ICC(2,1) (two-way random-effects absolute agreement), (2) ICC(3,1) (two-way mixed-effects consistency), (3) Krippendorff’s α for interval data, (4) Mean and Minimum pairwise Lin’s Concordance Correlation Coefficient (CCC) across all 10 clade pairs, and (5) Mean Tier SD (inter-clade SD averaged across tiers), alongside the maximum raw inter-clade standard deviation across tiers.

Out-of-sample holdout and leave-one-out validation. To confirm that cPEI captures transferable expression-efficiency signals rather than organism-specific sequence bias, cross-species generalization was evaluated across three complementary out-of-sample protocols alongside clade-stratified bootstrap resampling (§2.2). First, E. coli K-12 was excluded from all model training, and 18 additional bacterial species whose genome assemblies were resolved post-training were scored identically using the frozen model weights as strict blind holdouts (19 permanently held-out bacteria total). Second, within the 300-species bacterial corpus, generalization was tested on a locked phylum-stratified 149/151 forward–reverse split in which models were trained on 149 species and evaluated on the remaining 151, and then retrained on those 151 species to predict the original 149 (testing pilot 61-parameter as well as K = 7, 10, and 12 architectures; Supplementary Data S2). Third, because Fungi, Metazoa, Plants, and Archaea each contain between 7 and 16 species, every organism across those four clades (47 species in total) was evaluated by strict N − 1 Leave-One-Out (LOO) cross-validation: each target species was removed completely before retraining the 61-codon model from scratch (de novo DE, seed 42, tol = 10⁻⁴) and discretizing those fold weights into ten tiers prior to scoring the held-out proteome (Supplementary Data S2).

### 2.5 Statistical Analyses

All gene-level correlation analyses evaluated two-sided Spearman rank correlation (ρ) and Pearson linear correlation (r) against log10 empirical iBAQ protein abundance, avoiding distributional normality assumptions and outlier distortion across heavy-tailed proteomic dynamic ranges. Cross-species clade averages report arithmetic mean ± standard deviation across constituent species within each kingdom alongside unweighted five-clade means. Universal K-tier selection used N = 200 strictly paired, clade-stratified out-of-bag bootstrap replicates (∼63% training / ∼37% held-out species per clade), with pairwise model differences across paired replicates assessed by two-sided Wilcoxon signed-rank tests. Cross-kingdom concordance was quantified using two-way random-effects absolute-agreement intraclass correlation ICC(2,1), two-way mixed-effects consistency ICC(3,1), Krippendorff’s interval α, mean and minimum pairwise Lin’s concordance correlation coefficient (CCC) across all 10 clade pairs, and inter-clade tier standard deviation. Curve-shape significance against 3 × 50,000 uniform, log-uniform, and shuffled-wiring null ensembles used Phipson–Smyth exact empirical P-values (p = (k + 1) / (N + 1)), and scrambled-proteome curve asymmetry comparisons used paired t-tests, exact Mann–Whitney tests, and two-sample Kolmogorov–Smirnov tests. No statistical test assumptions were post hoc modified after inspection of holdout benchmarks.

### 2.6 Ethics Approval

Not applicable. This computational study analyzes exclusively publicly available genomic, tRNA-annotation, ribosome-profiling, and mass-spectrometry proteomics datasets and involves no human participants, patient records, or live animal experiments.

## RESULTS

### 3.1 Cross-Domain Performance Across All 347 Species

Across all eight model organisms in Table 1 (§1.3), the ten-tier cPEI model (*K* = 10) achieves the highest correlation with empirical protein abundance on every benchmark species tested, ranging from ρ = 0.499 in mouse and ρ = 0.500 in human up to ρ = 0.709 in budding yeast (*A. thaliana*, ρ = 0.527). This accuracy reflects genuine cross-species generalization rather than training-set memorization: *E. coli* K-12 was permanently excluded from all model fitting, yet the frozen universal weights predict its proteome strictly out of sample at ρ = 0.604.

Head-to-head comparison across these model systems separates three distinct failure modes among existing codon indices (Tables 1–2). Sequence-based CAI is competitive in *S. cerevisiae* (ρ = 0.604) and *E. coli* (ρ = 0.523) but collapses near zero in human (0.008) and mouse (0.028) and remains weak across Metazoa and Plants (0.137 and 0.189). Static tRNA-based indices (tAI and stAI) perform strongly in both yeasts (0.616–0.673) before dropping sharply in mammals (0.139–0.227), plants (0.244–0.282), and Archaea (tAI 0.171). Finally, genetic-algorithm-tuned gtAI transfers poorly outside *E. coli* (0.492) and budding yeast (0.545), dropping to 0.125–0.136 in mammals and turning negative in *S. pombe* (−0.140) and *A. thaliana* (−0.110).

Strict out-of-sample testing confirmed that this predictive accuracy transfers across held-out species in every domain (§2.4). In the phylum-stratified bacterial split (Figure 2), models trained on 149 species achieved a mean correlation of ρ = 0.586 on the 151 held-out bacteria—outperforming both CAI and tAI on every single species—and reached an almost identical ρ = 0.585 when the split was reversed, again beating CAI in 146 and tAI in 148 of 149 bacteria. Likewise, on the 18 post-training blind bacterial holdouts, the frozen ten-tier cPEI weights averaged ρ = 0.599 (remaining 0.599 across all 19 held-out bacteria with *E. coli* K-12 included), outperforming both CAI and tAI in all 18 organisms and tracking the clade-wide bacterial bootstrap estimate in Table 2 (Supplementary Figure S2). Finally, under complete *N* − 1 Leave-One-Out retraining across all 47 organisms in the four smaller clades, held-out predictions averaged ρ = 0.515 across kingdoms (from 0.421 in Plants and 0.498–0.507 in Archaea and Metazoa to 0.635 in Fungi), matching or closely tracking full-cohort estimates in human (ρ = 0.502), mouse (ρ = 0.500), and *Arabidopsis* (ρ = 0.519). Across all 47 LOO tests, the retrained models outperformed CAI on 42 species and tAI on 41 while recovering essentially the same codon ranking as the full consensus weights (mean ρ = 0.990; full per-species LOO results in Supplementary Data S2).

Across the full 347-species cohort (**Table 2**), cPEI outperforms CAI and tAI in every kingdom on both rank (ρ) and log-linear (*r*) correlation—improving clade-balanced accuracy by 56.7% over CAI (0.547 vs. 0.349) and 63.3% over tAI (0.547 vs. 0.335). Notably, even though cPEI is trained solely to maximize rank order (ρ), its log_10_-abundance Pearson correlation exceeds rank correlation (clade-balanced *r* = 0.556 vs. ρ = 0.547), showing quantitative orders-of-magnitude expression scaling rather than local rank overfitting.

### 3.2 Autonomous Recovery of Decoding Chemistry Without tRNA Inputs

#### 3.2.1 Weak Coupling to Static tRNA Gene Copy Numbers Across 8,490 Unseen Genomes

Classical codon indices derive their weights directly from genomic tRNA gene counts, whereas cPEI learns its weights solely from protein abundance without tRNA data. To test how closely cPEI weights track unexpanded tRNA gene dosage—deliberately isolating raw copy number prior to any assumed wobble rules—we correlated each organism’s direct Watson–Crick cognate tRNA gene copy numbers against its clade-specific cPEI weights across 8,490 unseen RefSeq genomes and the 347 training species. Across all five kingdoms, the coupling is weak: the median organism does not reach statistical significance (*p* > 0.05) in any clade, and the out-of-sample clade-balanced mean is only ρ = 0.168 ± 0.083 (**Table 3**; unconstrained 61-parameter weights show the same weak coupling, Supplementary Data §S4). On average, direct cognate tRNA copy numbers share only ≈2.8% of rank variance with cPEI weights (ρ^2^ = 0.028). Rather than simply tracking static gene counts, cPEI reflects downstream decoding biology—including wobble and inosine cross-decoding, widespread epigenetic silencing of redundant eukaryotic tRNA loci, post-transcriptional modifications, and regulated aminoacylation (19–23, 25, 27, 28); likewise, even after applying fixed wobble expansion in genomic tAI, accuracy remains well below cPEI across all five kingdoms (Table 2; ρ = 0.335 vs. 0.547).

#### 3.2.2 Unconstrained 61-Parameter Weights Recover Chemical Binding and Wobble Rules

Although the cPEI model is trained on absolute protein abundance with zero knowledge of tRNA pools, wobble geometries, amino acid identities, or modification enzymes (20, 29, 46), inspecting the 305 discrete codon observations (61 sense codons × 5 clades) reveals that the unconstrained 61-parameter weights autonomously reconstruct the thermodynamic hierarchy of ribosomal decoding:

**Wide Weight Gaps Within Synonymous Families:** Codons encoding the exact same amino acid separate sharply in learned weight. Within bacterial Arginine, optimal CGU scores 11.1× higher than synonymous CGG (and 34.2× higher than AGG); in Fungi, the CGU/CGG weight ratio reaches 31.0×.
**Domain-Specific Enzymatic Reversals:** The weights detect divergent enzymatic strategies across domains of life. In Archaea, which lack both bacterial *TadA* and eukaryotic ADAT adenosine deaminases (29, 47), the wobble efficiency hierarchy of multiple four-codon boxes is inverted relative to Eukaryotes and Plants — a domain-level biochemical distinction recovered solely from mass-spectrometry abundances.
**Recovery of Wobble Thermodynamics and Epitranscriptomic Modifications:** Across two- and four-fold degenerate families, the model consistently ranks pyrimidine-ending codons (C, U) above purine-ending codons (A, G) where canonical or inosine wobble applies, while accurately capturing clade-specific exceptions driven by 5-oxyacetyluridine (cmo^5^U_34_), queuosine (Q_34_), and 5-methoxycarbonylmethyl-2-thiouridine (mcm^5^s^2^U_34_) modifications (29, 46, 48–51). For example, in eukaryotic Isoleucine decoding — where a single ADAT-edited tRNA^Ile^(IAU) reads three codons (52)—the algorithm places both pyrimidine-ending codons (AUC and AUU) sharply above purine-ending AUA in all three clades (averaging 4.5× lower; range 2.8–7.3×), matching the instability of purine–purine I_34_:A pairing (29).

### 3.3 A Single Conserved Efficiency Curve Across Five Kingdoms and Its Ten-Tier Reduction

#### 3.3.1 Five Clades Rewire Codons Yet Share One Asymmetric Efficiency Curve

Although Bacteria, Archaea, Fungi, Plants, and Metazoa diverged billions of years ago and assign different individual codons to high versus low efficiency, sorting each clade’s 61 learned weights from highest to lowest efficiency (reflecting faster to slower translational decoding; §§2.2, 3.4–3.5) reveals one shared asymmetric curve: gradual steps across fast codons followed by a steep drop-off among the slowest codons (**Figure 3A**). Across all 305 sorted weights (5 clades × 61 codons), a single smooth fifth-order curve predicts any held-out clade with roughly the same error as natural clade-to-clade variation itself (leave-one-clade-out log-RMSE = 0.1443 vs. 0.1499; log-scale *R*^2^ = 99.4%, raw *R*^2^ = 99.9%; Supplementary Data S7.2).

**Figure 3.**
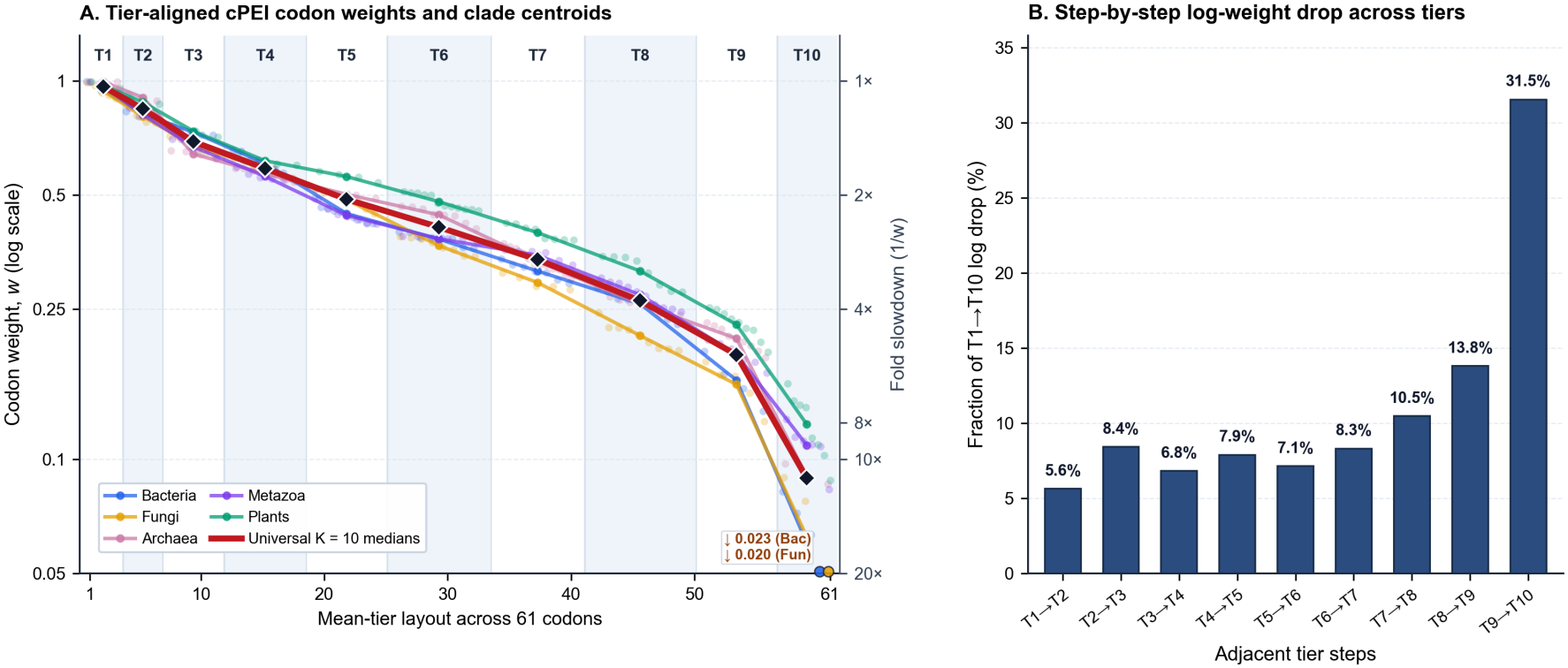
Shared Codon Efficiency Trajectory Across Five Kingdoms Reduced to Ten Universal Tiers. (A) All 305 clade-specific codon weights (5 clades × 61 sense codons; translucent points) grouped inside each clade’s K-Means tiers (T1–T10; five-clade mean tier layout along the horizontal axis) on a logarithmic scale (left axis) with equivalent fold slowdown 1/*w* (right axis; extreme rank-61 codons in Bacteria at 0.023 and Fungi at 0.020 indicated below the 0.05 floor). Colored lines connect each kingdom’s ten empirical tier centroids, and the bold red curve with navy diamonds tracks the canonical Universal K = 10 tier medians (0.966 down to 0.089; 10.83× total span). (B) Percentage of the total T1→T10 logarithmic range contributed by each adjacent tier step, showing gradual progression across fast tiers (5.6% at T1→T2) and a sharp slow-tail bottleneck (31.5% at T9→T10; 55.8% across the final three steps (T7→T10)).

Grouping those 61 continuous weights per clade into K = 10 shared discrete tiers retains 99.6% of unconstrained 61-parameter clade-balanced accuracy (ρ = 0.5465 vs. 0.5489; **Figure 3A**). Across *N* = 200 stratified bootstrap replicates (§2.2, Step 3), the polished universal weights span a 10.83-fold range from 0.966 ± 0.002 (Tier 1) down to 0.089 ± 0.006 (Tier 10; **Figures 4** and **5A**; 5-clade biological centroid SD ±0.022–0.048 across tiers; Supplementary Table S8a). Tier 1→2 accounts for only 5.6% of the total logarithmic slowdown, whereas Tier 9→10 accounts for 31.5% (5.6× larger) and the final three steps (T7→T10) carry 55.8% (**Figure 3B**).

**Figure 4.**
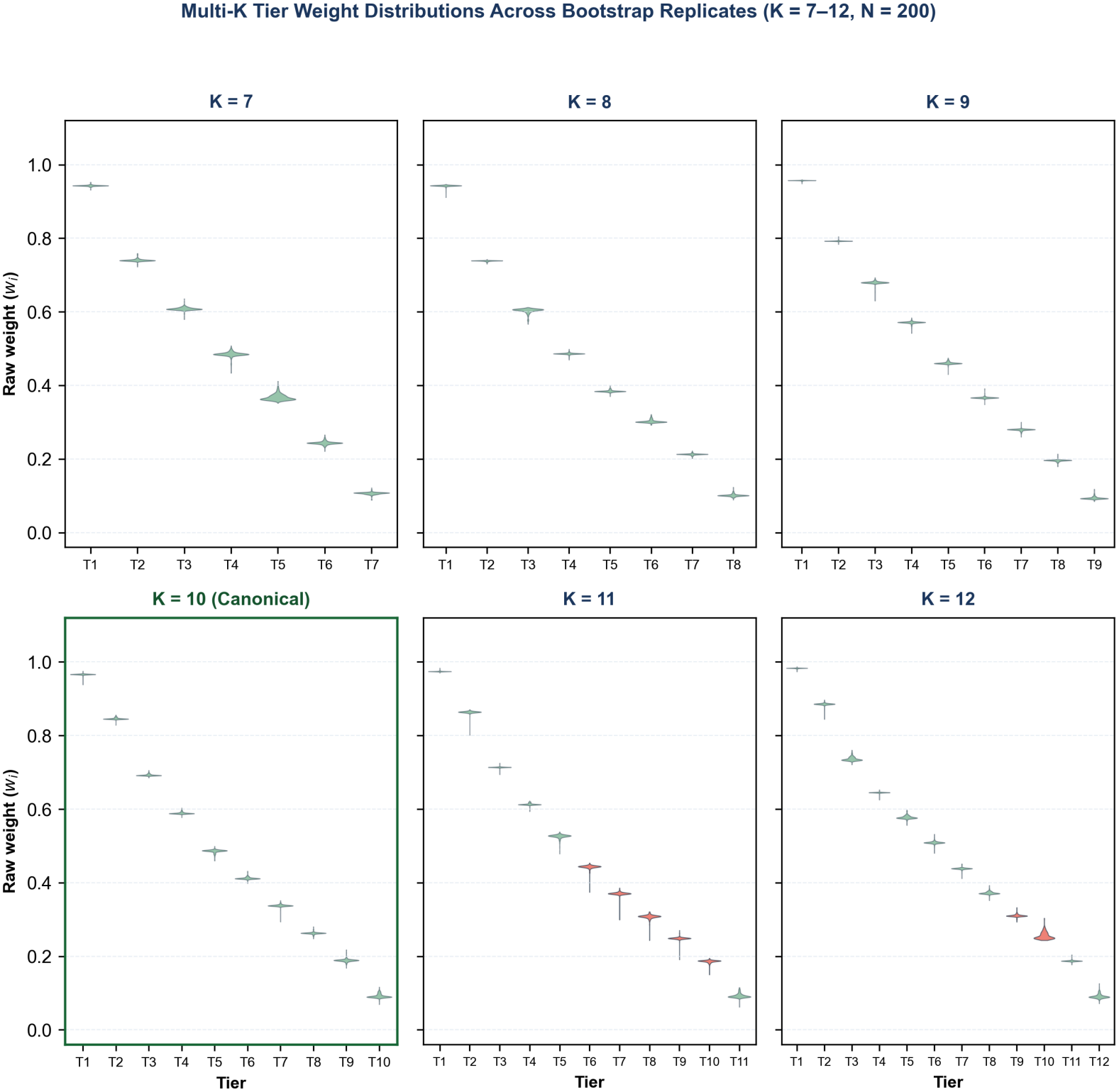
Multi-K Tier Weight Distributions Across Bootstrap Replicates (K = 7–12, N = 200). Violin plots showing universal tier weight distributions across N = 200 paired clade-stratified bootstrap replicates per architecture (K = 7–9 top row; canonical K = 10 and K = 11–12 bottom row), plotted on a shared y-axis. Green violins denote tiers that stay strictly separated across all 200 replicates, whereas red violins highlight adjacent tiers whose bootstrap distributions overlap, indicating a loss of tier separation under sampling variation.

**Figure 5.**
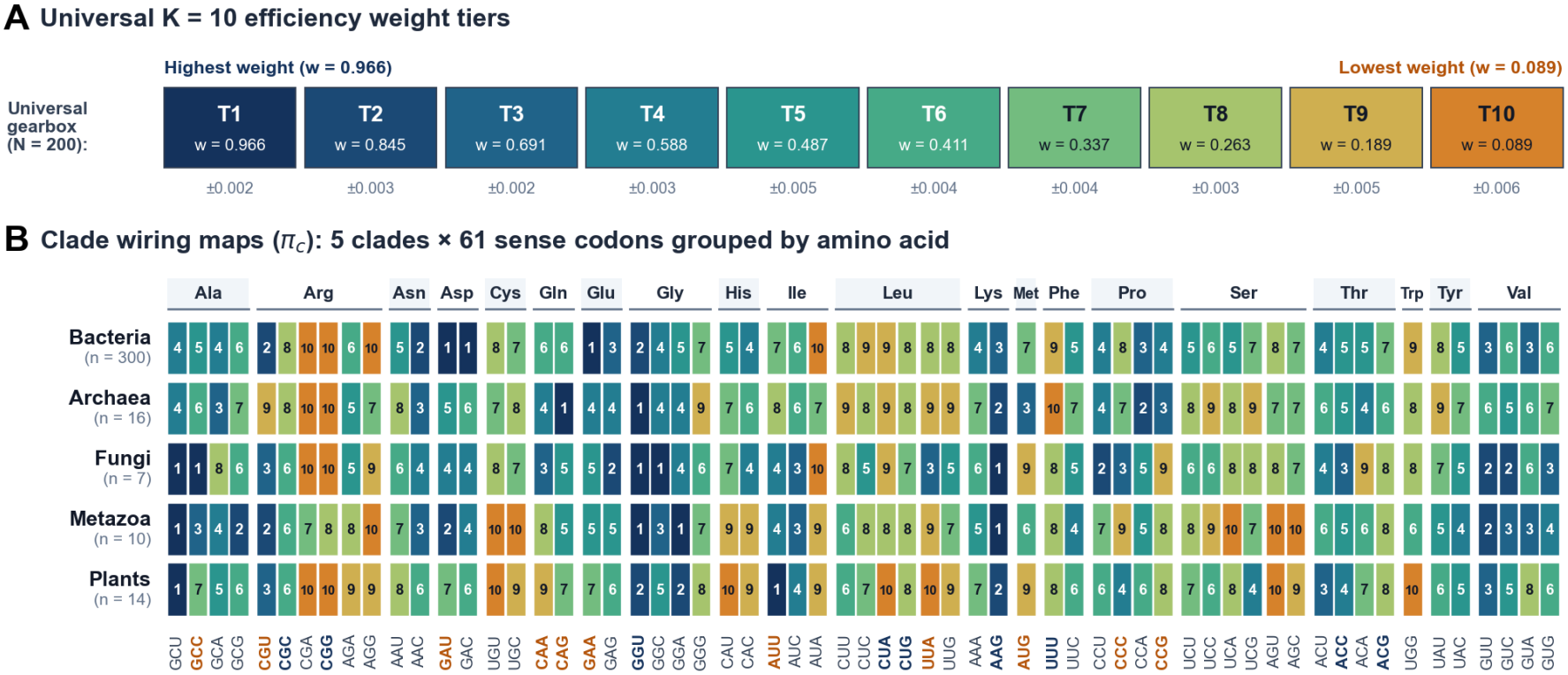
Universal Efficiency Tiers and Cross-Kingdom Codon Wiring (π_c_). (A) Color key for the ten canonical efficiency weights (*w*_1_–*w*_10_, median ± bootstrap SD across *N* = 200 paired clade-balanced bootstrap replicates, 0.966 down to 0.089; Supplementary Table S8a). Weights correlate inversely with *S. cerevisiae* Ribo-seq A-site dwell times (§3.4, ρ = −0.470, *p* = 1.3 × 10^−4^), linking higher weights to faster elongation. (B) Clade-specific codon-to-tier assignments (π_c_) across all five kingdoms and 61 sense codons grouped by amino acid (U, C, A, G third-base order; tile colors and numbers denote tiers 1–10). Codon labels beneath the heatmap are color-coded by cross-kingdom rewiring span (ΔT = max − min tier across clades): bold dark navy denotes conserved anchors (ΔT ≤ 2, *n* = 9), slate denotes moderate shifts (ΔT = 3–5, *n* = 41), and bold orange highlights major cross-kingdom rewirers (ΔT ≥ 6, *n* = 11). Full tier annotations are given in Supplementary Tables S6a–S6e.

#### 3.3.2 Validation Controls for the Bottleneck Curve

Four independent controls confirm that this asymmetric, slow-tail bottleneck curve reflects proteome-level selection rather than clustering or initialization artifacts (Supplementary Data S7.1, Figure S7, Table S7a):

**Outperforms uniform spacing.** Across K=3–16, empirical tier centroids outperform both endpoint-matched linear ramps (14/14 architectures) and constant fold-change geometric spacing (14/14; Figure S7B).
**Beats 150,000 random null draws.** Across three independent batches of 50,000 Monte Carlo draws evaluated strictly by clade-balanced ρ across all five clades against the canonical *K* = 10 wiring maps, 0/50,000 uniform decreasing vectors ([0.05, 1.0]; mean ρ = 0.5344 ± 0.0075), 0/50,000 log-uniform decreasing vectors (0.5288 ± 0.0118), and 0/50,000 shuffled codon-to-tier permutations (0.0035 ± 0.0623; *z* = +8.71) matched or exceeded canonical *K* = 10 accuracy (ρ = 0.5465; empirical *p* = 2.0 × 10^−5^ each; Supplementary Table S7a).
**Emerges from blind global optimization.** Starting from unsorted random logarithmic weights, all 20 blind clade-balanced DE trajectories with equal 20% weighting across all five kingdoms converged spontaneously with strict Tier 1–10 rank order directly onto the empirical bottleneck curve (clade-balanced ρ = 0.5466, *r* = 0.9996; 31.0% terminal T9→T10 drop and 54.5% across the final three steps (T7→T10); Supplementary Figure S7A, Table S7a).
**Collapses on scrambled proteomes.** When protein abundances are randomly shuffled across genes, DE can neither predict protein levels nor produce the slow-codon drop-off. Even with 61 free codon parameters, fits to scrambled proteomes yield virtually no abundance correlation (clade-balanced ρ = 0.038 vs. 0.549 on real proteomes). We also tested whether decoupling protein abundances from their linked genes erased the asymmetry of the slowdown by dividing each clade’s logarithmic drop across its three slowest tier steps by the drop across its three fastest tier steps, before and after shuffling. Across all five clades, the slow end fell roughly one-and-a-half times further than the fast end on real proteomes (mean ratio 1.48×), whereas shuffling flattened both ends to nearly the same slope (0.93×; paired t = 6.01, p = 0.0039, Supplementary Table S7a).

#### 3.3.3 Why Ten Categories: Curve Fidelity, Stability, and the Breakdown Beyond K = 10

To determine the optimal tier resolution without overfitting, we compared candidate architectures from K=6 through K=14 across identical N=200 paired bootstrap replicates (Table 4, Figure 4; full audits in Supplementary Tables S8b–S8d).

**Table 4.** Multi-Criterion Architecture Selection Across K = 6–14 (N = 200 Paired Bootstrap)

| **K** | **OOB Bal ρ** | **Overlap (%)** | **Min Cohen's *d*** | **RMSE** | **Max Shift** | **Isoacceptor (%)** | **Min Lin's CCC** |
|---|---|---|---|---|---|---|---|
| K=6 | 0.5429 | 0.0% | 13.0 | 0.216 | 0.175 | 83.8% | 0.948 |
| K=7 | 0.5446 | 0.0% | 14.9 | 0.183 | 0.116 | 85.7% | 0.974 |
| K=8 | 0.5459 | 0.0% | 22.1 | 0.168 | 0.116 | 85.7% | 0.969 |
| K=9 | 0.5463 | 0.0% | 26.4 | 0.152 | 0.169 | 88.6% | 0.942 |
| **K=10** | **0.5470** | **0.0%** | **16.7** | **0.144** | **0.099** | **88.6%** | **0.980** |
| K=11 | 0.5464 | 0.5% | 10.4 | 0.157 | 0.109 | 88.6% | 0.951 |
| K=12 | 0.5466 | 3.0% | 7.2 | 0.158 | 0.111 | 90.5% | 0.944 |
| K=13 | 0.5468 | 0.5% | 8.3 | 0.160 | 0.137 | 89.5% | 0.952 |
| K=14 | 0.5472 | 0.5% | 6.1 | 0.154 | 0.136 | 92.4% | 0.935 |

Multi-criterion comparison across N = 200 strictly paired bootstrap replicates per candidate tier count K = 6 through K = 14 (§2.2, §2.4). OOB Bal ρ reports the replicate-averaged clade-balanced out-of-bag Spearman rank correlation across held-out species (Table 2 averages across species over N = 200 replicates, yielding ρ = 0.547 at K = 10; log<sub>10</sub> Pearson r is archived in Supplementary Table S8b). Overlap (%) reports the percentage of the 200 replicates in which any adjacent universal tiers touch or invert, paired with Min Cohen's d—the smallest standardized mean separation across adjacent tier weight distributions. RMSE reports the log-scale root-mean-square error between the single universal K-tier curve and the five kingdoms' empirical centroid log-weights (directly comparable to the 0.150 cross-kingdom evolutionary noise floor; §3.3.1), while Max Shift gives the largest individual codon weight displacement across all 305 clade–codon assignments. Isoacceptor (%) reports the five-kingdom mean percentage of 21 codon-box-level families resolved across ≥2 tiers, and Min Lin's CCC reports the worst-case pairwise Lin's concordance correlation across all 10 kingdom pairs. Canonical K = 10 is highlighted; OOB Bal r, tightest raw boundary gaps, universal-curve R<sup>2</sup>, floor spans, ICC(2,1), ICC(3,1), and Krippendorff's α are archived in Supplementary Tables S8b–S8d.

Across K = 6–14, the candidate models fall into three clear groups (**Table 4**):

**Under-resolved (K = 6–9).** At K = 6–8, the model compresses the slow-codon tail (*w*_K_ = 0.100–0.127), leaving higher curve error and weaker out-of-bag prediction (**Table 4**; Supplementary Table S8b). Expanding to K = 9 brings RMSE down to 0.152 (still above the 0.150 cross-kingdom noise floor), but merges Archaea’s two fastest tiers into one, pulling cross-kingdom agreement down (Min Lin’s CCC = 0.942) and leaving codon shifts as large as 0.169.
**Optimal plateau (K = 10).** At K = 10, out-of-bag accuracy reaches its plateau (ρ = 0.5470), beating K = 9 in 152 of 200 paired replicates (*p* = 3.6 × 10^−17^). It is the only model whose curve error drops below the 0.150 cross-kingdom noise floor (RMSE = 0.144), keeping every codon across all five kingdoms within a 0.099 shift. Across all 200 replicates, K = 10 has zero tier overlaps (Min Cohen’s *d* = 16.7) and the strongest cross-kingdom agreement (Min Lin’s CCC = 0.980; **Figure 4**).
**Over-partitioned (K = 11–14) and log-space control.** Adding tiers beyond K = 10 brings no meaningful accuracy gain (≤ +0.0002), yet immediately introduces adjacent-tier overlaps (0.5%–3.0%) as tier separation drops sharply (Min Cohen’s *d* falls from 16.7 to 6.1–10.4; **Figure 4**), while curve fit and cross-kingdom agreement both worsen. As a clustering control, running K-Means directly in log space also lowers accuracy across K = 8–10 (ρ = 0.5455 vs. 0.5465 at K = 10) by isolating only 1–2 extreme outlier codons in the slowest bucket rather than stabilizing ∼5 slow codons in Tier 10 (Supplementary Data S7.2).

#### 3.3.4 Isoacceptor Completeness Check and Cross-Kingdom Convergence

Synonymous codon-box separation reaches 88.6% at K = 10–11 (**Table 4**; Supplementary Table S8c). Across the 21 codon-box-level isoacceptor families in each kingdom, the fraction split across at least two distinct efficiency tiers rises from 83.8% at K = 6 to 88.6% (93 of 105 kingdom–family pairs) at K = 10— spanning 95.2% (20/21) each in Fungi and Plants, 85.7% (18/21) each in Bacteria and Archaea, and 81.0% (17/21) in Metazoa. The remaining 12 unsplit pairs correspond to boxes whose unconstrained 61-parameter weights sit closely together rather than unresolved efficiency divergences.

Worst-case cross-kingdom agreement peaks cleanly at K = 10 (**Table 4**; Supplementary Table S8d). Treating each kingdom’s normalized K-Means centroid profile as an independent rater across K = 6–14 (§2.4) shows clear misalignment at K = 9 (Min Lin’s CCC = 0.942, raw Max Clade SD = 0.0891) and renewed fragmentation across K = 11–14 (Min Lin’s CCC = 0.935–0.952, raw Max Clade SD = 0.0643– 0.0738). By contrast, canonical K = 10 achieves the highest worst-case pairwise concordance of any architecture (Min Lin’s CCC = 0.980; Supplementary Table S8d archives Mean Lin’s CCC = 0.989, ICC(2,1) = 0.990, ICC(3,1) = 0.993, and Krippendorff’s α = 0.989) alongside the lowest maximum raw inter-clade dispersion (raw Max Clade SD = 0.0482; normalized Mean Tier SD = 0.0277).

### 3.4 Independent Biophysical Validation Against Ribosome Dwell Times

To test whether cPEI weights trained exclusively on steady-state protein abundances reflect physical elongation rates in vivo, we correlated the fungal cPEI weights against published empirical ribosomal A-site dwell times (Ribosome Residence Times) measured by ribosome profiling in S. cerevisiae (53, 54). Because higher cPEI weights correspond to faster elongation and shorter dwell times, a physically valid kinetic model must exhibit a strong negative correlation with empirical A-site residence time.

Across all 61 sense codons, the canonical ten-tier cPEI model achieves a strong inverse correlation with empirical *in vivo S. cerevisiae* ribosome A-site dwell times (54) (ρ = −0.470, *p* = 1.3 × 10^−4^), outperforming the unconstrained 61-parameter fungal vector (ρ = −0.457, *p* = 2.1 × 10^−4^; capturing 102.8% of the 61-parameter signal). That compressing 61 continuous parameters into ten universal tiers trained solely on steady-state proteomes predicts an independent physical ribosome-profiling assay better than 61 free codon weights confirms that K = 10 quantization filters estimation noise while preserving real elongation kinetics.

### 3.5 Clade-Specific Codon Assignments Track Known tRNA Modification Biology

Although all five clades share the same ten-tier spacing, individual codon assignments shift substantially across the tree of life (**Figures 5B and 6**). Because cPEI learns these assignments solely from 61 anonymous triplet counts and mass-spectrometry protein abundances—with no genetic code, tRNA gene counts, or wobble rules—established decoding pathways provide an independent biological check on the codon assignments and model (29, 46, 52; full 61-codon tables in **Supplementary Tables S6a–S6e**).

**Figure 6.**
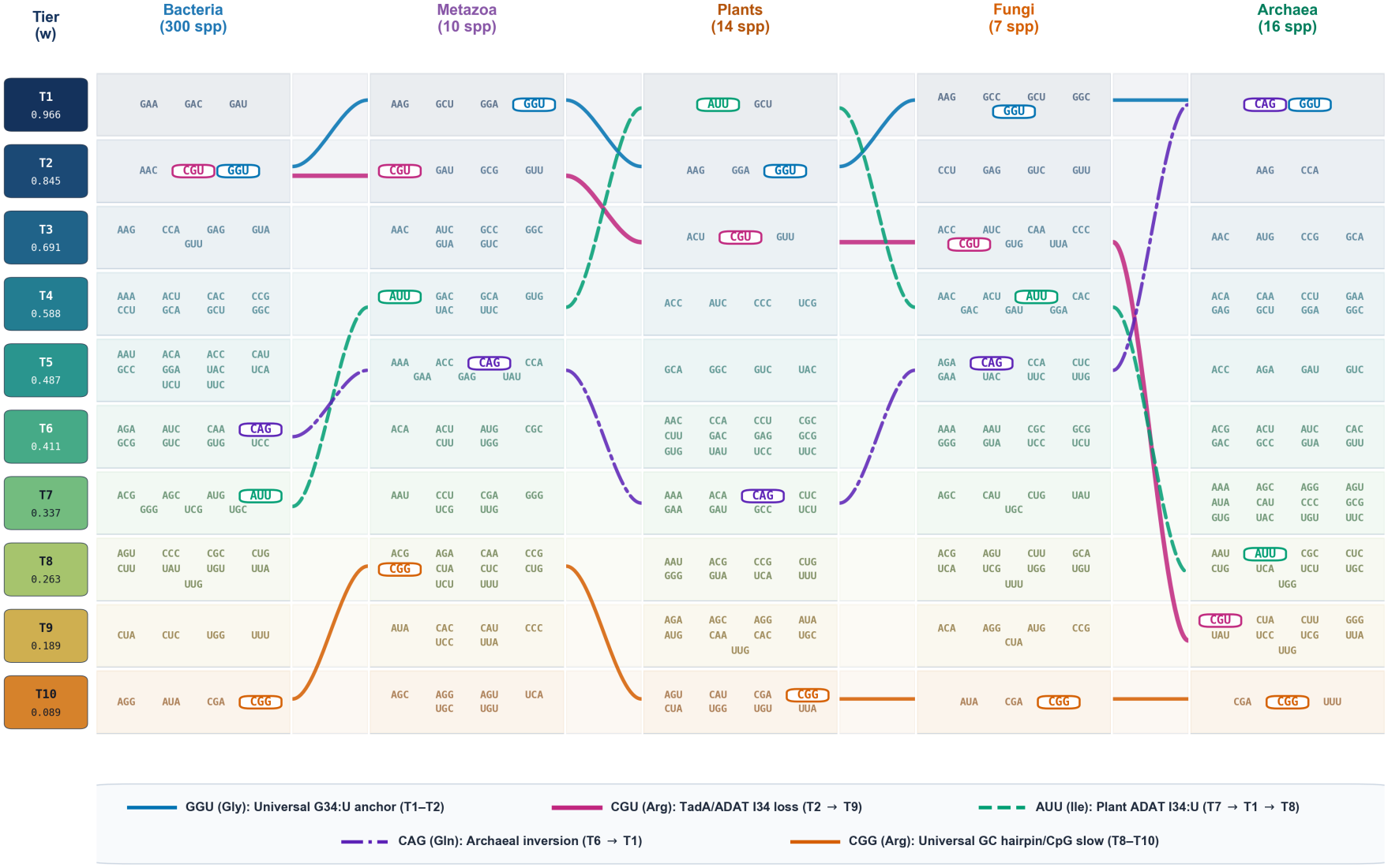
Tier-Organized Lineage Trajectories Across Five Kingdoms. Left: K = 10 color-tier key matching Figure 5A (*w*_1_ = 0.966 down to *w*_10_ = 0.089). Right: all 61 sense codons grouped by assigned tier (T1–T10) across Bacteria, Metazoa, Plants, Fungi, and Archaea. Five representative §3.5 mechanisms are traced by Bezier curves: CGU (Arg, solid magenta) descends from T2 in Bacteria and Metazoa through T3 (Plants and Fungi) to T9 in Archaea as TadA/ADAT I_34_ decoding is gained and lost; AUU (Ile, dashed green) peaks at T1 in Plants (from T7 Bacteria and T4 Metazoa) via ADAT-edited I_34_:U wobble before falling through T4 (Fungi) to T8 in Archaea; CAG (Gln, dash-dot purple) ascends inversely from T6/T5 into T1 in Archaea via s^2^U pairing; GGU (Gly, solid blue) stays locked in Tiers 1–2; and CGG (Arg, solid orange) remains confined to slow bottleneck tiers (T8–T10). Full tables are in Supplementary Tables S6a–S6e.

#### Conserved Anchors and Universal Physical Constraints

Even without knowing which codons encode which amino acids, cPEI places nine codons within two tiers across all five clades (ΔT ≤ 2; highlighted in bold navy in **Figure 5B**)—spanning universal fast codons such as GGU (Gly) and AAG (Lys), consistent intermediates, and universal slow codons such as CGG (Arg) and UUU (Phe); the single-tRNA tryptophan codon UGG likewise stays slow across kingdoms (Tiers 6–10, ΔT = 4).

Across every clade, cPEI also independently recovers core biophysical constraints established by decades of mechanistic ribosome work. In phenylalanine, canonical G:C-paired UUC consistently outranks wobble-paired UUU by 2–4 tiers (Tiers 4–7 vs. 8–10)—matching Crick’s classic wobble penalty (15) as well as stopped-flow kinetics (55), molecular dynamics simulations (56), and single-molecule FRET experiments showing G_34_:U wobble triggers reversible accommodation stalls on the ribosome (57). Similarly, CGG sits near the bottom in every domain alongside GC-rich mRNA hairpins shown to stall translation in *E. coli* reporter screens (58) and single-ribosome optical-tweezers force traces (59), while internal AUG remains slow outside Archaea (Tiers 6–9 vs. Tier 3), echoing tRNAscan-SE genome surveys showing cells keep elongator tRNA^Met^(CAU) pools much scarcer than initiator tRNAs (15, 19).

At the absolute bottom tier (Tier 10), cPEI cleanly isolates the exact stall codons independently mapped by decades of bacterial and yeast genetics. In Bacteria, Tier 10 isolates all four classic ribosome-stalling codons (AGG, AUA, CGA, CGG) established by 2D-PAGE tRNA measurements (60), TadA and TilS enzyme assays (47, 61), and mRNA-structure profiling (58). In Fungi, Tier 10 isolates the exact three yeast Ribosome-associated Quality Control (RQC) stall codons (AUA, CGA, CGG) defined independently by ribosome profiling (62, 63), yeast genetic reporter screens (64), collided-ribosome cryo-EM with reconstituted RQT splitting assays (65), and hairpin screens (58).

#### Cross-Domain Natural Experiments: Modification Gain, Specialization, and Loss

Beyond universal constraints, evolution repeatedly gained, broadened, or lost tRNA modification enzymes across domains— creating natural experiments where dependent codons sit in faster tiers wherever each enzyme is active (**Table 5**):

**Inosine wobble editing (CGU and AUU):** cPEI naturally places Arg CGU near the top (Tiers 2–3) in every domain that edits wobble A_34_ to inosine (I_34_; and in Plants, where cytoplasmic A_34_ pairs directly as A_34_:U, see below), then drops it seven tiers to Tier 9 in Archaea, where A-to-I editing is missing (ΔT = 7; **Figure 6**; **Table 5**). It captures the eukaryotic expansion of that editing enzyme too: Ile AUU climbs from prokaryotic Tiers 7–8 to Tier 4 in Fungi and Metazoa and Tier 1 in Plants (ΔT = 7). That split follows decades of bench biochemistry: enzyme purification and mutagenesis proved bacterial TadA edits only tRNA^Arg^(ACG) (47)—a single-target restriction conserved in *Arabidopsis* chloroplast AtTadA RNAi knockdowns (66)—whereas yeast purification showed eukaryotic ADAT2/3 widens editing across additional codon boxes (52), phylogenetic surveys confirmed Archaea lack A-to-I editing altogether (29, 47), and *Neurospora* Ribo-seq showed I_34_ speeds decoding of U-ending codons (62).
**Isoleucine AUA across all three domains:** cPEI cleanly separates the three independent evolutionary solutions for reading AUA—placing it at Tier 10 in Bacteria, Tiers 9–10 in eukaryotes, and a faster Tier 7 in Archaea (ahead of archaeal AUU at Tier 8). That three-way split mirrors the distinct mechanisms established experimentally: bacterial TilS lysidine (k^2^C_34_) defined by enzymatic tRNA reconstitution (61), slow eukaryotic I_34_:A wobble pairing profiled by *Neurospora* Ribo-seq (62), and archaeal TiaS agmatidine (agm^2^C_34_) resolved by LC-MS, TiaS kinase biochemistry, and ribosome cryo-EM (67–69).
**Making, scavenging, or losing queuosine (GAU):** cPEI tracks domain-level presence of the wobble queuosine (Q_34_) pathway on U-ending Asp GAU (**Table 5**). GAU sits at Tier 1 in Bacteria (*de novo* Q_34_ synthesis; 29, 70) and Tier 2 in Metazoa (dietary/microbial queuine salvage; 70), shifts to Tier 4 in Fungi (mixed presence across yeasts), and drops to Tier 5 in Archaea (absent; 29) and Tier 7 in Plants (lost in *Arabidopsis* and many land plants; 70; ΔT = 6). Functional experiments—*Xenopus* oocyte microinjections (71), *Drosophila* cross-species genomics and kinetic modeling (72), and Ribo-seq in queuine-deprived human cells and germ-free mice (73)—likewise show Q_34_ specifically supports U-ending decoding when queuine is available.
**U_34_ thiolation and cognate tRNA tuning (GAA, CAG, UUA):** Finally, cPEI picks up how 2-thiolation (s^2^U) tunes A- vs. G-ending codon pairs in each domain (**Figure 6**; **Table 5**). In Bacteria, mnm^5^s^2^U_34_ lifts Glu GAA (Tier 1) above wobble-decoded GAG (Tier 3) and Gln CAG (Tier 6); in Fungi, an expanded Elongator-modified tRNA^Leu^(UAA) pool lifts Leu UUA to Tier 3 (ΔT = 7); and in Archaea, where s^2^U focuses tRNA^Gln^(UUG) on A-ending CAA (Tier 4), abundant cognate tRNA^Gln^(CUG) drives Gln CAG into Tier 1. These preferences match proton NMR (51) and *E. coli*/human tRNA^Lys^ anticodon stem-loop NMR (74) showing 2-thiolation locks a C3′-endo sugar pucker favoring A-ending pairs over G wobble, alongside yeast HPLC and Elongator mutant genetics defining mcm^5^s^2^U_34_ (48, 75) and archaeal NcsA biochemistry proving essential s^2^U thiolation (76).

**Table 5.** Natural-Experiment Scorecard: Blind cPEI Marker-Codon Tiers vs. Known Enzyme Presence Across Five Clades.

| **Pathway Natural Experiment** | **Independent Prediction** | **Enzyme / Pathway Active** | **Enzyme Absent / Limited** | **Shift** |
|---|---|---|---|---|
| **Inosine editing (CGU)** | Faster with TadA / ADAT A<sub>34</sub>→I<sub>34</sub> | T2–T3 (Bac, Met, Pla, Fun) | T9 (Archaea) | **+7 tiers (ΔT = 7)** |
| **Expanded ADAT I<sub>34</sub>:U (AUU)** | Faster with eukaryotic ADAT2/3 | T1–T4 (Pla, Fun, Met) | T7–T8 (Bac, Arc) | **+7 tiers (ΔT = 7)** |
| **Queuosine on Asp (GAU)** | Faster where Q34 is active | T1–T2 (Bac de novo, Met salvage) | T5–T7 (Arc absent, Pla lost) | **+6 tiers (ΔT = 6)** |
| **U<sub>34</sub> thiolation / tRNA<sup>Gln</sup>(CUG) (CAG)** | Faster in archaeal s<sup>2</sup>U / cognate regime | T1 (Archaea) | T5–T7 (Bac, Euk) | **+6 tiers (ΔT = 6)** |
| **Elongator tRNA<sup>Leu</sup>(UAA) (UUA)** | Faster with expanded fungal pool | T3 (Fungi) | T8–T10 (others) | **+7 tiers (ΔT = 7)** |

Canonical K = 10 tiers (T1 = fastest, T10 = slowest) from Figure 5B and Supplementary Tables S6a–S6e, pairing published pathway presence/absence with blind cPEI marker-codon placement.

**Lineage-Specific Overlays Within Clades (Supplementary Tables S6a–S6e).** Remaining shifts largely follow clade-specific biology reported across independent studies:

**Bacteria (Table S6a):** Proline CCA, CCG, and CCU sit high in Tiers 3–4 while CCC drops to Tier 8, matching 30S X-ray crystal structures of the cmo^5^U_34_ wobble modification (49) and *Salmonella* growth and frameshifting assays on proline tRNAs (50). More broadly, slower pyrimidine wobble codons land in Tiers 7–9, consistent with arrested elongation states resolved by *E. coli* ribosome cryo-EM (77).
**Fungi (Table S6b):** Alanine GCC jumps to Tier 1, compared to Tier 7 in Plants, matching comparative and population genomics of GC-biased gene conversion in fungi (4, 8, 78). Conversely, CUG remains slow at Tier 7—consistent with sparse usage across standard fungi, and Tier 8 placement across non-fungal clades, alongside evolutionary avoidance of its ambiguous reassignment in *CTG*-clade yeasts, where *RBP1* reporter sequencing and mass spectrometry proved *C. albicans* decodes CUG as serine rather than leucine (79), *in vivo* tRNA-charging measurements and *URA3* genetic rescue assays showed it remains ambiguously mischarged with ≈3% leucine (80), and comparative fungal genomics confirmed this instability purged CUG from conserved leucine sites into standard leucine codons (81, 82).
**Metazoa (Table S6c):** AAG and GGA sit together in Tier 1, matching Ribo-seq and protein-aggregation assays in Elongator/thiolation mutants (6) plus yeast HPLC genetics of wobble uridine modifications (75, 83). At the slow end, the CG-containing codons ACG, CCG, and CGG cluster in Tier 8. In vertebrates, those CG-ending codons align with long-term DNA methylation loss (13) and innate immune degradation of CG-rich RNA by the zinc-finger antiviral protein ZAP, as shown by CLIP-seq RNA-binding maps and knockout-rescue assays with CG-enriched HIV-1 (84), while leucine codons as a group remain slow across Metazoa (Tiers 6–9, with CUG staying at Tier 8 as in Bacteria, Archaea, and Plants). Finally, AGG converges on Tier 10 alongside Ser and Cys (UGC, UGU), matching scarce AGG tRNA pools (8), competitive human serine tRNA isoacceptor regulation (85), and redox- or stress-coupled translational throttling pathways (86).
**Plants (Table S6d):** GGA sits near the top in Tier 2, consistent with conserved Elongator (mcm^5^U) wobble modification (75). Slower wobble-dependent codons such as ACA and CUC fall in Tier 7, aligning with relaxed plant wobble decoding—specifically cDNA sequencing and mass spectrometry showing unedited cytoplasmic A_34_ in plant tRNA^Arg^(ACG) (87) and gene-gun (biolistic) chloroplast tRNA knockouts demonstrating that single-tRNA “superwobbling” in threonine and leucine boxes works at reduced efficiency (30). Finally, Ala GCC drops to Tier 7 (versus Tier 1 in Fungi) alongside slow CUG in Tier 8, matching sparse cognate tRNA pools (8).
**Archaea (Table S6e):** Rapid codons such as GGU (Tier 1) along with GCU and GAA (Tier 4) stay fast, matching archaeal tRNA core modifications—archaeosine G^+^15 resolved by comparative genomics and mass spectrometry (88, 89) and *TrmI* installation of the m^1^I57 precursor m^1^A57/58 shown by 2D-TLC/HPLC (90)—as well as thermophilic prokaryote codon-usage analyses (91).

## DISCUSSION

### 4.1 Decoding Chemistry Over Gene Dosage: What cPEI Captures and Bypasses

Architecturally, the cPEI scoring function is a per-codon geometric mean across the open reading frame, homologous in mathematical form to CAI and tAI. However, because its training target is terminal iBAQ protein abundance, the learned weights integrate all coding-sequence determinants of steady-state protein yield, including ribosomal elongation speed, codon-mediated mRNA stability, co-translational folding efficiency, and amino-acid composition (4–6, 43, 63, 92–94). This integration is a strength rather than a confound: a synonymous codon that transits the A-site rapidly but destabilizes the transcript or induces misfolding reduces net protein output, and cPEI penalizes it accordingly. That codon composition alone predicts roughly a quarter to half of the rank variance in empirical proteome abundance across benchmark organisms (**Table 1**; and ≈21–26% on average across Plant, Metazoan, and Archaeal clades, **Table 2**)— without promoter, mRNA-level, or protein-turnover inputs—reflects intense stabilizing selection to minimize mistranslation, misfolding, and expression noise across highly expressed genes (95–97).

This integrated optimization target also explains why cPEI weights correlate only weakly with genomic tRNA gene copy numbers across both the 8,490-species validation cohort (clade-balanced ρ = 0.168) and the 347 training species (ρ = 0.198) (§3.2.1). Beyond the technical artifacts of tRNA gene annotation, such as SINE retrotransposon mimicry, pseudogenes, and assembly gaps (§1.2), these results suggest that cross-species codon optimality cannot be reduced to static tRNA gene dosage alone. Instead, it reflects the net biochemical constraints of the modified decoding machinery. By optimizing directly against empirical protein levels, cPEI captures the downstream effects of anticodon modifications and wobble geometry that gene counts cannot distinguish. Similarly, sequence-bias metrics such as CAI collapse in mammals (ρ = 0.008– 0.028; **Table 1**) because regional GC content and CpG isochore structure overwhelm translational selection signals (13).

Consider a tRNA whose anticodon carries inosine: it reads several codons, but the genome encodes it only once. Any metric based solely on tRNA gene counts therefore assigns the same score to every codon that tRNA decodes, regardless of how differently each codon-anticodon pair actually behaves in the ribosome. In both bacteria and fungi, tRNA^Arg^(ICG) decodes CGU through the pyrimidine-purine I_34_:U wobble pair and CGA through the sterically strained purine-purine I_34_:A geometry, yet raw tRNA gene counts cannot distinguish these codons at all, because both receive identical supply from the same isoacceptor gene. To break this degeneracy, metrics such as tAI must hard-code domain-specific A-to-I editing assumptions and fixed, yeast-calibrated wobble penalties (I_34_:U *s* = 0.0, I_34_:C *s* = 0.28, I_34_:A *s* = 0.9999) *a priori*—an approach that breaks down whenever modification pathways diverge across lineages (such as Archaea, which lack A-to-I editing entirely and drop CGU to Tier 9). Without any knowledge of tRNA genes, wobble rules, or inosine chemistry, cPEI places those codons at opposite extremes of the gearbox in both bacteria and fungi, assigning CGU to Tiers 2–3 and CGA to Tier 10, recovering the several-fold kinetic separation between these wobble geometries directly from protein output.

Although *E. coli*, the organism on which CAI was originally constructed, was permanently excluded from the cPEI training corpus, cPEI achieves a strong out-of-sample correlation on this true holdout species (ρ = 0.604, consistent with the bacterial clade mean of 0.585 ± 0.061). This strongly suggests that the learned weights capture genuine biochemical constraints rather than organism-specific sequence biases.

This generalization extends beyond a single holdout organism. To ensure head-to-head benchmarks against tRNA-dependent baselines (tAI, stAI, gtAI) used identical species sets, the bacterial training corpus was restricted to the 300 species whose proteomics records resolved automatically to matched genome assemblies with tRNA annotations during corpus curation. Eighteen additional bacterial proteomes whose genome accessions failed initial automated linking—and therefore never entered DE training, holdout tuning, or weight polishing—were subsequently matched manually in NCBI RefSeq and annotated *de novo* with tRNAscan-SE 2.0 in bacterial mode (yielding an average of 64 ± 18 high-confidence tRNA genes per genome) only after all cPEI weights were frozen, providing a strictly blind external validation cohort. As cPEI itself needs no tRNA data, these 18 species—spanning three phyla and averaging ≈2,000 quantified proteins each—can be scored directly with the final ten-tier cPEI weights. The ten-tier cPEI model achieves a mean ρ = 0.599 (0.599 ± 0.047 across all 19 true-holdout bacteria including *E. coli*), matching the 22,040 out-of-sample bacterial bootstrap evaluations (ρ = 0.585 ± 0.061), outperforming CAI (ρ = 0.489) on 18 of 18 species (19 of 19 including *E. coli*), and outperforming tAI (ρ = 0.376) on 18 of 18 species (Supplementary Figure S2, Supplementary Data S2). Likewise, strict *N* − 1 Leave-One-Out retraining across all 47 smaller-clade species confirms that cPEI generalizes without memorizing individual eukaryotic or archaeal proteomes (§3.1).

### 4.2 The Universal Efficiency Envelope, Parsimonious Categorization, and Semilog Bottleneck Control

A central finding of this work is that codon-driven protein abundance across all three domains of life is organized around one smooth conserved efficiency envelope that reduces parsimoniously into ten universal tiers (≈11-fold span; §3.3.1, §3.3.3; **Figures 3** and **5A**). Even after ≈3.5 billion years of divergence and different tRNA modification toolkits (TadA, ADAT2/3, TilS, TiaS, Elongator), all five clades trace the same bottom-heavy profile and align onto closely matched tiers (§3.3.4; **Table 4**), even while reassigning individual codons across lineages (**Figure 5**). Combined with our proteome-level controls and ribosome profiling (§3.3.2, §3.4), this indicates that shared decoding constraints preserve the same efficiency envelope across multi-seed runs, while lineage biology governs where each codon sits along it.

Two biophysical and statistical principles explain why a single continuous curve coexists with an optimal ten-category representation and why the slowest tiers exert such disproportionate control over protein output:

**1. Low-Dimensional Universal Curve vs. Parsimonious K = 10 Categorization:** Ribosomes *in vivo* operate along a smooth, low-dimensional efficiency landscape rather than 61 independent codon-level parameters or ten rigid hardware gears. Across all five kingdoms, roughly five shape parameters capture the entire 61-codon efficiency curve down to the natural variation between lineages (*w* = exp(*P*_5_); §3.3.1; Supplementary Data S7.2), pointing to a conserved biophysical trade-off between fine-tuning among fast codons and steep penalties at slow codons. However, retaining 61 continuous weights per clade risks fitting organism-specific abundance noise and hinders cross-clade comparison. Averaging ten independent optimizer seeds into a multi-seed consensus suppresses single-run optimization noise, and K = 10 provides the parsimonious reduction: the minimum granularity that reaches the slow-codon floor while keeping zero bootstrap overlap defects, minimizing universal-curve log-scale RMSE, and maximizing worst-case cross-kingdom concordance (Min CCC; §3.3.3–§3.3.4; **Table 4**), all while capturing over 99.5% of 61-parameter proteome accuracy and outperforming 61 free fungal parameters on independent yeast ribosome dwell times (§3.4). Grouping the ≈4.8 slowest codons into Tier 10 regularizes estimation noise without fracturing the tail into noisy single-codon buckets, whereas adding further tiers above K = 10 subdivides crowded intermediate weights and introduces boundary crossings without improving out-of-sample proteome prediction.
**2. Semilog Bottleneck Mechanics Govern Expression-Efficiency Control:** Because gene-level cPEI accumulates codon scores through a geometric mean (summing ln *w*), uniform arithmetic shifts produce strongly asymmetric logarithmic leverage across the efficiency curve. Stepping from Tier 1 to Tier 2 (0.966 → 0.845) accounts for just 5.6% of the total logarithmic span, whereas the terminal drop from Tier 9 to Tier 10 (0.189 → 0.089) accounts for 31.5%—a 5.6-fold larger logarithmic penalty—and the final three steps entering Tiers 8–10 (T7→T10) together carry 55.8% of the total logarithmic penalty (**Figure 3B**, Supplementary Table S8a). Single-molecule optical tweezers tell the same pause-dominated story: ribosomes step across codons in milliseconds but stall for seconds at rate-limiting barriers (59). In biological terms, tweaking fast Tier 1–4 codons barely nudges output, whereas adding even a small cluster of Tier 8–10 brake codons slows translation dramatically—explaining why real proteomes, across every spacing and curve-shape control (§3.3.2; Figure S7), consistently favor this slow tail.

### 4.3 Proteome-Wide Clues Behind Wobble Genetics and Footprint Noise

Because cPEI learns codon weights directly from steady-state proteomes across hundreds of unperturbed species, it offers an independent *in vivo* check on classic wobble puzzles and noisy footprinting assays:

**Why Bacterial cmo^5^U_34_ Wobble Looks Balanced in Three Boxes Yet Splits in Proline:** Early structural models predicted that C-ending codons should struggle wherever bacterial cmo^5^U_34_ reads four-codon boxes (49, 50, 98), whereas later *in vivo* genetics showed those differences largely flatten out in living cells (50). Our bacterial weights match that picture cleanly (**Figure 5**; Supplementary Table S6a): in Valine, Alanine, and Threonine—where dedicated cognate G_34_ tRNAs back up C-ending codons alongside cmo^5^U_34_ (**Table 3**; Supplementary Data)—C- and G-ending partners sit in the same or adjacent tiers (GCC/GCG and GUC/GUG within 0–1 tiers; ACC/ACG within two). In Proline, where that backup tRNA (*proL*) is missing across many lineages, CCC leans on slower cmo^5^U_34_:C wobble and drops well behind CCG and the rest of the box (49, 50).
**Denoising Small Clades Against Ribosome Profiling:** Against empirical A-site dwell times in yeast (54), our ten universal tiers agree even more closely than the unconstrained 61-parameter fungal model (§3.4). Since those 61 fungal weights come from just seven species, collapsing them into ten shared cross-kingdom gears appears to wash out small-sample estimation noise rather than overfitting—giving a clean proteome-derived cross-check on noisy footprinting assays (53).

### 4.4 Kinetic Brakes in Clinical Genetics, Synthetic Biology, and AI Codon Optimization

The stratification of the genetic code into ten discrete efficiency tiers reinforces the principle that optimal translation is not synonymous with maximal elongation speed. As the nascent polypeptide emerges from the ribosomal exit tunnel, conserved clusters of slow codons (Tiers 8–10) act as programmed kinetic brakes, pausing elongation at domain boundaries to allow autonomous co-translational folding and prevent inter-domain misfolding (7, 99, 100). Displacing these kinetic brakes via synonymous mutations can alter substrate specificity, trigger cotranslational degradation, and drive human disease, as classically demonstrated in *MDR1* (P-glycoprotein) and *CFTR* (9, 101–103). Conversely, standard industrial codon optimization algorithms routinely replace all native codons with Tier 1–2 codons to maximize CAI, obliterating native Tier 8–10 pause sites and frequently resulting in insoluble inclusion bodies (7, 9, 99, 100, 104).

The failure of heuristic indices in complex eukaryotes (**Tables 1–2**) has prompted the field to move beyond classical codon optimization toward deep-learning codon language models (33–35). While these models capture rich sequence context, including synonymous-constrained pretraining to isolate codon-level patterns in SynCodonLM (35), they rely on massive sequence corpora, high-dimensional embeddings, and task-specific fine-tuning rather than providing mechanistic insight into why specific codons are favored or penalized. cPEI occupies a distinct position in this landscape: with ten universal tier weights and a clade-specific wiring lookup table (**Figures 5–6**, Supplementary Table S8a, and Supplementary Tables S6a–S6e), it provides a transparent, biophysically interpretable framework for codon harmonization in which a native gene’s synonymous tier profile can be mapped within each amino acid onto a heterologous host without requiring organism-specific retraining—providing concrete testable designs for future wet-lab expression benchmarks.

### 4.5 Limitations and Future Directions

While cPEI outperforms legacy indices across all five kingdoms, it extracts a clade-averaged, steady-state kinetic profile. In multicellular eukaryotes and stressed microbes, cellular tRNA pools and modification states (such as nutrient-dependent Queuosine Q_34_ levels or stress-induced mcm^5^s^2^U reprogramming) vary dynamically across tissues, developmental stages, and disease states (21–23, 27, 73). Furthermore, position-specific interactions, such as 5’ ramp dynamics, mRNA secondary structure near the start codon (2, 3, 58), and dicodon pair synergy (105), are not explicitly captured by a geometric mean over single-codon weights. Training groups also vary widely in size (7–16 species in eukaryotes and archaea versus 300 in bacteria), leaving smaller clades noisier around tier cutoffs—which is why averaging across ten independent optimizer seeds helps hold the shared curve steady even when borderline codons shift slightly. Finally, we recognize that the relationship between proteome-derived codon efficiency and physical translation speed remains largely inferred. Strictly speaking, cPEI models the relationship between coding-sequence codon composition and steady-state mass-spectrometry protein abundance, which integrates elongation kinetics alongside protein turnover, peptide detectability (106), and mRNA stability (93). Although the inverse correlation with yeast ribosome A-site dwell times (§3.4) and recovery of wobble-decoding chemistry (§3.5) support elongation speed as a primary driver, further experimental work is needed to determine how speed-independent effects—such as codons or codon groups that improve transcript stability independently of ribosome transit rate—contribute to the efficiency–speed relationship. Additional extensions of the cPEI framework will integrate tissue-resolved proteomes, condition-specific epitranscriptomic profiles, and local sequence context to model dynamic translational regulation.

## Supporting information

Supplementary Tables Data (Excel Workbook, Sheets 0-13)

## ACKNOWLEDGEMENTS

The authors gratefully acknowledge the Foren Family Foundation for their generous philanthropic support, which established the Donald Foren Fellowship in direct support of D.L.T.’s doctoral research on this project.

The authors would like to thank Drs. Thomas J. Magliery, Joshua J. Blakeslee, and Brandon J. Biesiadecki, members of D.L.T.’s Ph.D. advisory committee, whose rigorous questioning, biophysical insights, and constructive guidance strengthened the theoretical and analytical framework of this manuscript.

During preparation of the computational pipelines and visualization scripts, the authors used Google Antigravity (with multiple underlying large language models) for coding assistance and debugging. All software, statistical outputs, scientific claims, and final manuscript content were independently directed, executed, verified, and approved by the authors, who take full responsibility for the work.

## AUTHOR CONTRIBUTIONS

Derek L. Thompson: Conceptualization, Data curation, Formal analysis, Investigation, Methodology, Software, Validation, Visualization, Writing – original draft, Writing – review & editing. William C. Ray: Conceptualization, Funding acquisition, Project administration, Resources, Supervision, Writing – review & editing.

## SUPPLEMENTARY DATA

Supplementary Data are available alongside this preprint. Supplementary materials include Supplementary Data S1–S2 (Measurement-Indexed Isoform Deduplication Sensitivity Validation, Table S1; and Bacterial Forward–Reverse Holdout Validation, True Blind Holdout Analysis, and Non-Bacterial Leave-One-Species-Out Cross-Validation, Tables S2a–S2e and Figure S2), Supplementary Methods S3–S5 (tRNA Gene Annotation Pipeline, tRNA Gene Copy Number Capping and Michaelis–Menten Validation with Tables S4a– S4b, and Baseline Index Specifications), Supplementary Data S6 (Complete Clade-Specific K=10 Codon Wiring Maps, Tables S6a–S6e), Supplementary Data S7 (Efficiency Curve Geometry, Shape Null Controls, and Continuous Dimensionality, Tables S7a–S7b and Figure S7), Supplementary Data S8 (Canonical Gearbox Weights and Multi-K Selection Audit, Tables S8a–S8d), and species-level benchmark tables across the 347 training organisms, 18 blind holdout species, and 8,490-genome RefSeq validation cohort; and tabular workbook Supplementary_Tables_Data.xlsx.

## DATA AVAILABILITY

The standalone cPEI scoring and benchmark verification package, the canonical K=10 weight vectors and clade wiring tables, the 347-species training and 19-species holdout benchmark tables, the RefSeq validation cohort manifest (n = 8,801 scanned entries yielding n = 8,490 strictly out-of-sample validation genomes), and the correlation tables and scripts required to reproduce Table 3 are publicly available at https://github.com/ThompsonBiology/cPEI and permanently archived on Zenodo at https://doi.org/10.5281/zenodo.25068366 (upstream commercial/TEMPO optimization tooling remains separate). All proteomic abundance datasets analyzed in this study were obtained from public repositories: PaxDB v4.0/v5.0 (https://pax-db.org/) and PRIDE (https://www.ebi.ac.uk/pride/), paired with NCBI RefSeq coding sequences (https://www.ncbi.nlm.nih.gov/refseq/).

