## Supplementary Data (Methods, Tables S1-S8, and Figures S2, S7) for "The Universal Gearbox: Discrete Translational Efficiency Tiers Predict Protein Expression Across All Domains of Life"

[1] Biophysics Graduate Program, The Ohio State University, Columbus, OH 43210, USA
[2] The Abigail Wexner Research Institute, Nationwide Children’s Hospital, Columbus, OH 43205, USA
[3] Department of Pediatrics, The Ohio State University, Columbus, OH 43210, USA
[*] To whom correspondence should be addressed: Derek L. Thompson. Email: thompson.2408@osu.edu. Correspondence may also be addressed to William C. Ray. Email: ray.29@osu.edu | ORCIDs: D.L.T. 0009-0000-0723-2216; W.C.R. 0000-0002-4207-250X


### Supplementary Methods and Data

#### S1. Measurement-Indexed Isoform Deduplication Sensitivity Validation

In eukaryotic proteomes (Fungi, Metazoa, and Plants), alternative splicing produces multiple RefSeq coding sequence isoforms mapping to the same locus or PaxDB protein abundance entry (prokaryotic Bacteria and Archaea are intronless and match 1:1 by locus or protein identifier). During data curation, each unique PaxDB abundance measurement record (36, 37) is assigned a sequential measurement index, and RefSeq CDS entries are linked using a multi-tier identifier bridge spanning RefSeq protein_id, locus_tag, gene symbol, and db_xref qualifiers alongside STRING/Ensembl peptide maps (41), Gramene/MyGene cross-references, and MMseqs2 reciprocal best-hit sequence bridging (≥98% amino acid identity, ≥95% coverage). Whenever multiple annotated transcript isoforms map to the same PaxDB measurement index, measurement-indexed deduplication retains only the single longest annotated CDS (after removing initiator ATG and stop codons). This 1:1 deduplication matches PaxDB’s gene-centric canonical abundance reporting (36, 37) and avoids giving multi-isoform gene families disproportional weight in organism-level Spearman rank correlation, while remaining faithful to MS proteomics evidence showing that most highly expressed genes produce a single dominant isoform (42, 43).

To quantify sensitivity to isoform selection, we evaluated the canonical $K=10$ Universal Gearbox across all 10 Metazoan training proteomes (71,097 unique gene–abundance pairs vs. 312,203 un-deduplicated isoform rows; Table S1) under four matching rules: (i) Longest CDS per unique PaxDB measurement (production pipeline), (ii) Exact RefSeq protein_id priority where available before longest-CDS tie-break, (iii) Shortest CDS per unique PaxDB measurement, and (iv) Un-deduplicated retention of all matched isoforms. Across all 10 species (mean 4.4× isoform inflation, ranging from 1.7× in *Caenorhabditis elegans* to 8.8× in *Homo sapiens*), gene-level cPEI scores under Longest-CDS and Exact protein_id selection exhibit near-identity (mean Pearson $r = 0.9894$, range 0.9703–1.0000), and organism-level Spearman correlations against intensity-based absolute quantification (iBAQ) mass-spectrometry protein abundance remain closely aligned across Longest ($\rho = 0.5142$ in the deduplication benchmark, matching the finalized $M = 10$ consensus mean $\rho = 0.5135$ within max $|\Delta\rho| = 0.0014$ across all 10 species), Exact protein_id ($\rho = 0.5151$), and Shortest-CDS ($\rho = 0.5027$) strategies. In contrast, omitting measurement-indexed deduplication reduces organism-level correlation by 0.049 on average (mean $\rho = 0.4650$), confirming that strict 1:1 measurement indexing—rather than sensitivity among coding isoforms of the same locus—is the critical design requirement. Because geometric-mean cPEI is invariant to constant multiplicative rescaling, these isoform-deduplication rankings are identical under unpinned ($0.966 \rightarrow 0.089$) and Tier-1-normalized ($1.000 \rightarrow 0.092$) canonical $K=10$ weights.

**Table S1. Measurement-Indexed Isoform Deduplication Sensitivity Validation (Metazoa, n = 10)**

| Species | $N_{1:1}$ | $N_{raw}$ | Inflation | r(L, P) | $\rho_{Long}$ | $\rho_{PID}$ | $\rho_{Short}$ | $\rho_{Raw}$ |
|---|---|---|---|---|---|---|---|---|
| *Bos taurus* | 7,950 | 30,527 | 3.8× | 0.9891 | 0.4962 | 0.5014 | 0.4922 | 0.4302 |
| *Caenorhabditis elegans* | 7,543 | 13,052 | 1.7× | 0.9965 | 0.6080 | 0.6023 | 0.5876 | 0.5955 |
| *Canis lupus familiaris* | 6,414 | 22,879 | 3.6× | 1.0000 | 0.5095 | 0.5087 | 0.4975 | 0.4618 |
| *Danio rerio* | 7,661 | 27,910 | 3.6× | 0.9936 | 0.5040 | 0.5062 | 0.4969 | 0.4280 |
| *Drosophila melanogaster* | 6,564 | 16,917 | 2.6× | 0.9997 | 0.5249 | 0.5239 | 0.5233 | 0.5627 |
| *Gallus gallus* | 6,236 | 28,621 | 4.6× | 0.9918 | 0.5133 | 0.5170 | 0.5108 | 0.4425 |
| *Homo sapiens* | 8,244 | 72,870 | 8.8× | 0.9764 | 0.5001 | 0.5022 | 0.4669 | 0.4487 |
| *Mus musculus* | 7,336 | 40,960 | 5.6× | 0.9703 | 0.5005 | 0.4930 | 0.4815 | 0.4364 |
| *Rattus norvegicus* | 7,775 | 37,995 | 4.9× | 0.9793 | 0.5026 | 0.5132 | 0.4874 | 0.4341 |
| *Sus scrofa* | 5,374 | 20,472 | 3.8× | 0.9969 | 0.4825 | 0.4833 | 0.4832 | 0.4105 |
| **Metazoa Total / Mean** | **71,097** | **312,203** | **4.4×** | **0.9894** | **0.5142** | **0.5151** | **0.5027** | **0.4650** |

Measurement-indexed isoform deduplication sensitivity validation across the 10 Metazoan training proteomes. $N_{1:1}$ denotes deduplicated 1:1 gene–abundance pairs; $N_{raw}$ denotes total matched CDS rows prior to deduplication; Inflation = $N_{raw} / N_{1:1}$; $r(L, P)$ is the organism-level Pearson correlation between gene cPEI scores produced by Longest-CDS ($\rho_{Long}$) and Exact RefSeq protein_id-first ($\rho_{PID}$) matching; $\rho_{Short}$ and $\rho_{Raw}$ report Spearman correlations against PaxDB iBAQ under Shortest-CDS selection and un-deduplicated multi-isoform retention, respectively. Table S1 reports the complete four-strategy sensitivity audit ($\rho_{Long}$ mean = 0.5142); under finalized $M = 10$ consensus weights (0.966 → 0.089), Longest-CDS mean $\rho$ across the 10 Metazoa is 0.5135 (max $|\Delta\rho| = 0.0014$ across all species).

### S2. Forward-Reverse Holdout Validation

#### S2.1 Species Partitioning

The 318 bacterial species with quantitative iBAQ data were divided into a training list (157 species) and a test list (161 species) prior to any model fitting, stratified by phylum. Of these, 149 training-list species and 151 test-list species resolved automatically to matched genome assemblies with tRNA gene annotations during initial corpus curation. The remaining 18 species (8 from the training list, 10 from the test list) failed initial automated genome-assembly linking and were therefore excluded from all differential evolution (DE) training so that tAI and its derivatives could be evaluated alongside cPEI on identical species sets. These 18 assemblies were manually resolved in NCBI RefSeq and annotated de novo with tRNAscan-SE 2.0 only after all cPEI weights were frozen; because cPEI requires no tRNA data, they constitute a strictly blind post-training external holdout cohort analyzed separately in §S2.4.

All 151 species in the forward test partition (Table S2a) and all 149 species in the reciprocal reverse partition (Table S2b) possessed valid CDS and empirical iBAQ abundance measurements along with curated tRNAscan-SE counts, enabling complete evaluation across the 300-species bacterial corpus.

#### S2.2 Forward Holdout (Train 149 → Validate 151)

**Table S2a. Forward Bacterial Holdout Performance (Train 149 → Validate 151)**

| Metric | Mean $\rho$ | Median $\rho$ | SD | N |
|---|---|---|---|---|
| tAI (dos Reis) | 0.350 | 0.351 | 0.112 | 151 |
| CAI (Sharp & Li) | 0.467 | 0.473 | 0.095 | 151 |
| cPEI K=7 | 0.581 | 0.588 | 0.058 | 151 |
| **cPEI K=10** | **0.586** | **0.593** | **0.059** | **151** |
| cPEI K=12 | 0.587 | 0.595 | 0.060 | 151 |

Summary of per-species Spearman rank correlations ($\rho$) against empirical iBAQ mass-spectrometry protein abundance across all 151 bacterial holdout species from the 151-species test partition, evaluated using models trained solely on the complementary 149-species partition (§S2.1). Compares tAI (dos Reis; 14), CAI (Sharp & Li; 12, top 5% abundant genes per species), and discrete cPEI architectures ($K = 7, 10, 12$); Mean $\rho$, Median $\rho$, standard deviation (SD), and evaluated species count ($N$) match Main Figure 2A.

#### S2.3 Reverse Holdout (Train 151 → Validate 149)

**Table S2b. Reverse Bacterial Holdout Performance (Train 151 → Validate 149)**

| Metric | Mean $\rho$ | Median $\rho$ | SD | N |
| --- | --- | --- | --- | --- |
| tAI (dos Reis) | 0.353 | 0.375 | 0.103 | 149 |
| CAI (Sharp & Li) | 0.472 | 0.485 | 0.087 | 149 |
| cPEI K=7 | 0.579 | 0.585 | 0.061 | 149 |
| **cPEI K=10** | **0.585** | **0.591** | **0.061** | **149** |
| cPEI K=12 | 0.585 | 0.591 | 0.061 | 149 |

Reciprocal reverse holdout summary evaluating models trained on the 151-species bacterial partition against all 149 species from the complementary 149-species partition (corresponding to Main Figure 2B). Baseline definitions and reported metrics follow Table S2a.

The forward and reverse results are closely symmetric (Tables S2a–S2b, Main Figure 2): mean $\rho$ values for cPEI K=10 differ by only 0.002 (0.586 vs. 0.585), outperforming both CAI (151/151 forward, 146/149 reverse) and tAI (151/151 forward, 148/149 reverse) across complementary halves of the bacterial corpus.

#### S2.4 True Holdout Species (N = 18)

The 18 excluded species span three phyla (Actinomycetota, $n = 1$; Bacillota, $n = 8$; Pseudomonadota, $n = 9$) and four classes, averaging 1,970 quantified proteins per species (range: 1,097–3,189). Full taxonomy and per-species results are provided in Supplementary_Tables_Data.xlsx (Worksheet 5, 5_Holdout_Bacteria_319) and holdout_blind_18.csv in the Zenodo reproducibility archive.

To enable a complete comparison, full genomic FASTA sequences for all 18 species were obtained from NCBI RefSeq and scanned with tRNAscan-SE 2.0.12 in bacterial mode (-B), applying the same Infernal bit-score threshold ($\geq 50.0$) used for the main corpus. This yielded between 34 and 113 high-confidence tRNA genes per genome (mean: $64 \pm 18$), permitting tAI computation for all 18 species (Table S2c).

**Table S2c. True Blind Bacterial Holdout Performance (Post-Training Resolved Cohort, N = 18)**

| Metric | Mean $\rho$ | Median $\rho$ | SD | N |
| --- | --- | --- | --- | --- |
| tAI (dos Reis) | 0.376 | 0.379 | 0.115 | 18 |
| CAI (Sharp & Li) | 0.489 | 0.510 | 0.098 | 18 |
| cPEI K=7 | 0.594 | 0.591 | 0.048 | 18 |
| **cPEI K=10** | **0.599** | **0.598** | **0.048** | **18** |
| cPEI K=12 | 0.598 | 0.597 | 0.047 | 18 |

True blind holdout evaluation across the 18 bacterial species whose genome assemblies failed initial automated linking—excluding them from all DE training and holdout splits—and were resolved manually in NCBI RefSeq after all cPEI weights were frozen (§S2.4). tAI was scored post hoc from de novo tRNAscan-SE 2.0.12 annotations (Infernal bit-score $\geq 50.0$), CAI from each organism's top 5% abundant genes, and cPEI from the frozen $K = 7$, 10, and 12 models (corresponding to Figure S2).

Cross-species tAI achieves a modest correlation (mean $\rho = 0.376$, SD = 0.115), consistent with the main holdout results (§S2.2–S2.3) and §3.2.1’s finding that direct cognate tRNA gene counts share minimal rank variance with cPEI weights. Across these 18 blind holdout organisms, canonical unpinned K=10 weights (0.966 down to 0.089) achieve a mean $\rho = 0.599$ (SD = 0.048; $0.599 \pm 0.047$ across all 19 including *E. coli* K-12), outperforming CAI (0.489) and tAI (0.376) on 18 of 18 species (19 of 19 when *E. coli* K-12 is included), consistent with the bootstrap-derived out-of-sample estimate from the main training corpus ($\rho =$

0.585 ± 0.061; Figure S2) and confirming generalization to organisms excluded from all stages of model development.

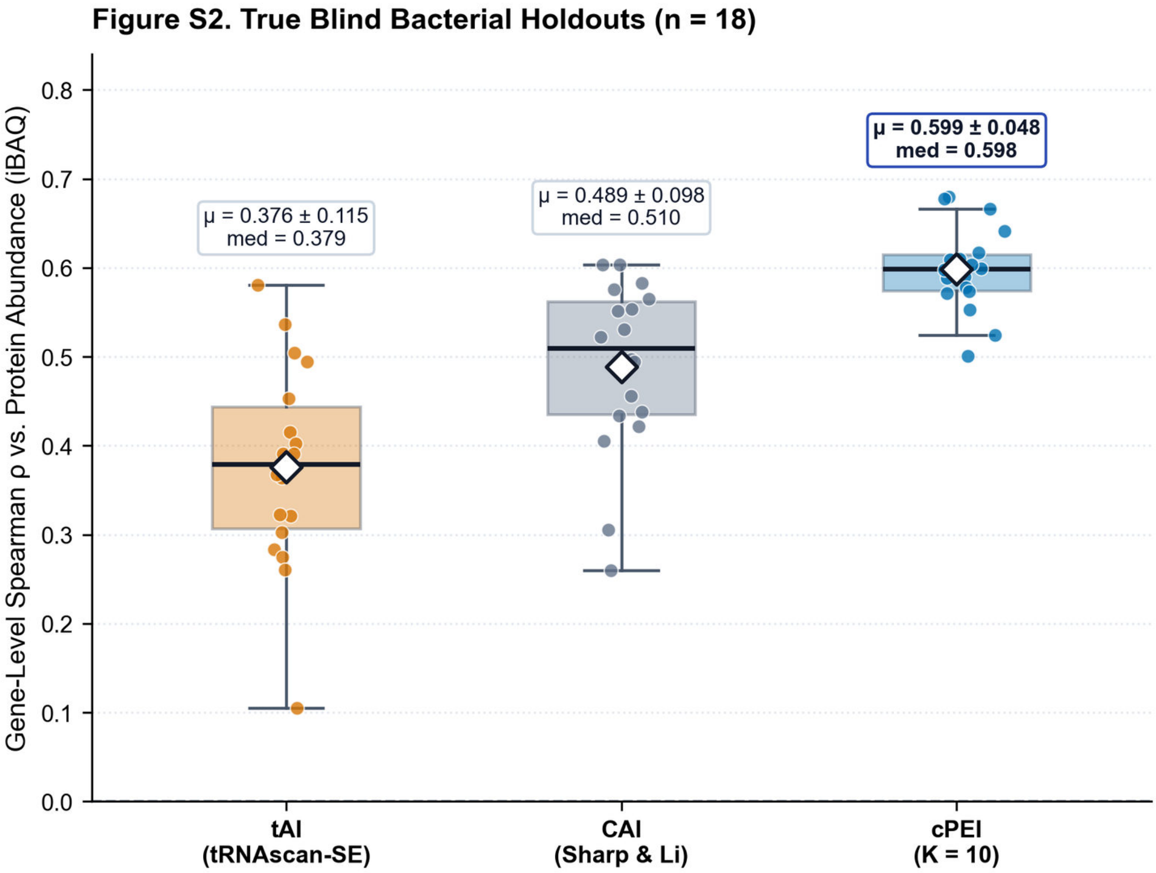


**Figure S2. True blind bacterial holdouts (n = 18 post-training resolved species excluded from all DE training and 149/151 holdout splits; §S2.4).** Box-and-strip plots show per-species Spearman $\rho$ against empirical iBAQ protein abundance for tAI (annotated de novo with tRNAscan-SE 2.0.12 in bacterial mode; mean $\rho = 0.376 \pm 0.115$), top-5% CAI (mean $\rho = 0.489 \pm 0.098$), and canonical K=10 cPEI scored with frozen universal weights (mean $\rho = 0.599 \pm 0.048$; $0.599 \pm 0.047$ across all 19 including *E. coli* K-12), outperforming both CAI and tAI on 18/18 blind species (19/19 including *E. coli* K-12).

#### S2.5 Non-Bacterial Leave-One-Species-Out Cross-Validation (N = 47)

Whereas the 300 bacterial training proteomes support phylum-stratified 50/50 split validation (§S2.1–S2.3) and an external 18-species blind cohort (§S2.4), the four remaining clades span smaller species counts (Plants, $n = 14$; Metazoa, $n = 10$; Fungi, $n = 7$; Archaea, $n = 16$; $N = 47$ species and 237,888 quantified proteins total). To test whether learned codon efficiencies generalize strictly out-of-sample across every eukaryotic and archaeal proteome without overfitting small clades, we performed complete $N - 1$ leave-one-species-out (LOO) cross-validation for each organism across all four clades (Main Methods §2.2). In each fold, holding out one target species completely, all 61 codon efficiency weights were re-optimized de novo from scratch via DE (seed = 42, tol = $10^{-4}$, maxiter = 500, popsize = 20) over the $N_c - 1$ remaining clade members and compressed into $K = 10$ tiers by within-fold K-Means clustering before scoring the held-out proteome strictly out-of-sample (Tables S2d–S2e).

Across all four kingdoms (unweighted four-clade mean), out-of-sample LOO $K = 10$ achieves $\rho = 0.515$ (0.515 vs. 0.515 for unconstrained LOO 61-parameter weights and 0.537 for full-clade $M = 10$ consensus $K = 10$), substantially exceeding CAI (0.319) and tAI (0.331; Table S2d). Across all 47 held-out organisms (macro-mean $\rho = 0.497$ vs. 0.519 full-clade $K = 10$; mean $\Delta = -0.022$), LOO $K = 10$ retains near-full accuracy in flagship model organisms including *Homo sapiens* (0.502 vs. 0.500 full-clade), *Mus musculus* (0.500 vs. 0.499), and *Arabidopsis thaliana* (0.519 vs. 0.527), and outperforms CAI on 42/47 species

(89.4%) and tAI on 41/47 species (87.2%; Table S2e). Furthermore, every held-out 61-codon LOO vector closely recovers the full-clade $M = 10$ consensus ranking (mean vector Spearman $\rho = 0.990$ across all 47 folds; minimum = 0.958 in *Candida albicans* when holding out one of only seven fungi), confirming that cPEI weights reflect robust clade-wide efficiency parameters rather than single-species memorization.

##### Table S2d. Non-Bacterial Leave-One-Species-Out Cross-Validation Summary (N = 47)

| Clade (N) | CAI $\rho$ | tAI $\rho$ | LOO 61p $\rho$ | LOO K=10 $\rho$ | Full K=10 $\rho$ | K=10 Beats (CAI / tAI) | Vec $\rho$ (Min) |
| --- | --- | --- | --- | --- | --- | --- | --- |
| Plants (n = 14) | 0.189 | 0.298 | 0.423 | 0.421 | 0.452 | 13/14 / 13/14 | 0.992 (0.969) |
| Metazoa (n = 10) | 0.137 | 0.216 | 0.507 | 0.507 | 0.513 | 9/10 / 9/10 | 0.994 (0.979) |
| Fungi (n = 7) | 0.609 | 0.641 | 0.635 | 0.635 | 0.665 | 5/7 / 3/7 | 0.979 (0.958) |
| Archaea (n = 16) | 0.339 | 0.171 | 0.495 | 0.498 | 0.517 | 15/16 / 16/16 | 0.992 (0.985) |
| **4-Clade Mean** | **0.319** | **0.331** | **0.515** | **0.515** | **0.537** | **—** | **0.989 (0.958)** |
| All 47 Species (Macro-Mean) | 0.292 | 0.288 | 0.497 | 0.497 | 0.519 | 42/47 / 41/47 | 0.990 (0.958) |

Summary of strict $N - 1$ Leave-One-Species-Out (LOO) cross-validation across all 47 non-bacterial organisms spanning Plants, Metazoa, Fungi, and Archaea (Main Methods §2.2). Each LOO fold re-optimized all 61 codon weights de novo (seed = 42, tol = $10^{-4}$) using only $N_c - 1$ training species and clustered weights into $K = 10$ tiers via within-fold K-Means before evaluating the held-out organism. 4-Clade Mean (highlighted) reports the unweighted average across the four clades (matching main text §3.1, $\rho = 0.515$); All 47 Species reports the 47-organism unweighted macro-mean and total win counts; Vec $\rho$ (Min) gives the Spearman rank correlation between each held-out 61-codon LOO vector and the full-clade $M = 10$ consensus vector.

##### Table S2e. Per-Species Leave-One-Species-Out Generalization Across All 47 Non-Bacterial Proteomes

| Clade | Species | N Genes | CAI | tAI | LOO 61p | LOO K=10 | Full K=10 | Δ(LOO−Full) | Vec $\rho$ |
| --- | --- | --- | --- | --- | --- | --- | --- | --- | --- |
| Plants | *Arabidopsis thaliana* | 20,039 | 0.158 | 0.244 | 0.515 | 0.519 | 0.527 | −0.007 | 0.991 |
| Plants | *Artemisia annua* | 9,352 | 0.132 | 0.323 | 0.422 | 0.422 | 0.430 | −0.008 | 0.995 |
| Plants | *Chlamydomonas reinhardtii* | 2,421 | 0.489 | 0.510 | 0.612 | 0.616 | 0.622 | −0.006 | 0.994 |
| Plants | *Emiliania huxleyi* | 12,729 | 0.280 | 0.317 | 0.365 | 0.357 | 0.463 | −0.106 | 0.977 |
| Plants | *Glycine max* | 3,128 | 0.110 | 0.210 | 0.299 | 0.305 | 0.309 | −0.004 | 0.996 |
| Plants | *Gossypium hirsutum* | 8,728 | 0.025 | 0.294 | 0.435 | 0.433 | 0.437 | −0.004 | 0.998 |
| Plants | *Nicotiana benthamiana* | 2,827 | 0.123 | 0.146 | 0.345 | 0.341 | 0.353 | −0.012 | 0.996 |
| Plants | *Nicotiana tabacum* | 9,230 | 0.123 | 0.343 | 0.493 | 0.490 | 0.497 | −0.007 | 0.997 |
| Plants | *Oryza sativa* | 5,543 | 0.287 | 0.276 | 0.200 | 0.184 | 0.388 | −0.204 | 0.969 |
| Plants | *Physcomitrium patens* | 8,257 | 0.429 | 0.487 | 0.557 | 0.559 | 0.561 | −0.002 | 0.996 |
| Plants | *Solanum lycopersicum* | 10,003 | 0.098 | 0.307 | 0.385 | 0.384 | 0.391 | −0.006 | 0.996 |
| Plants | *Solanum tuberosum* | 7,418 | 0.079 | 0.237 | 0.423 | 0.425 | 0.428 | −0.004 | 0.997 |
| Plants | *Triticum aestivum* | 8,130 | 0.204 | 0.237 | 0.458 | 0.466 | 0.487 | −0.021 | 0.992 |
| Plants | *Zea mays* | 14,356 | 0.112 | 0.234 | 0.412 | 0.395 | 0.441 | −0.047 | 0.995 |
| Metazoa | *Bos taurus* | 7,950 | −0.002 | 0.199 | 0.495 | 0.495 | 0.495 | 0.000 | 0.996 |
| Metazoa | *Caenorhabditis elegans* | 7,543 | 0.597 | 0.595 | 0.564 | 0.564 | 0.607 | −0.042 | 0.979 |
| Metazoa | *Canis lupus* familiaris | 6,414 | 0.008 | 0.145 | 0.511 | 0.508 | 0.509 | −0.001 | 0.997 |
| Metazoa | *Danio rerio* | 7,661 | 0.199 | 0.020 | 0.499 | 0.496 | 0.504 | −0.008 | 0.995 |
| Metazoa | *Drosophila melanogaster* | 6,564 | 0.391 | 0.412 | 0.506 | 0.507 | 0.525 | −0.018 | 0.990 |
| Metazoa | *Gallus gallus* | 6,236 | 0.132 | 0.192 | 0.506 | 0.510 | 0.512 | −0.001 | 0.995 |
| Metazoa | *Homo sapiens* | 8,244 | 0.008 | 0.163 | 0.502 | 0.502 | 0.500 | +0.002 | 0.997 |
| Metazoa | *Mus musculus* | 7,336 | 0.028 | 0.179 | 0.499 | 0.500 | 0.499 | +0.001 | 0.996 |
| Metazoa | *Rattus norvegicus* | 7,775 | 0.009 | 0.016 | 0.502 | 0.501 | 0.503 | −0.002 | 0.997 |

| Clade | Species | N Genes | CAI | tAI | LOO 61p | LOO K=10 | Full K=10 | Δ(LOO−Full) | Vec ρ |
| --- | --- | --- | --- | --- | --- | --- | --- | --- | --- |
| Metazoa | *Sus scrofa* | 5,374 | 0.003 | 0.237 | 0.484 | 0.482 | 0.482 | 0.000 | 0.995 |
| Fungi | *Candida albicans* | 4,203 | 0.603 | 0.693 | 0.620 | 0.630 | 0.705 | −0.075 | 0.958 |
| Fungi | *Cryptococcus deneoformans* | 2,369 | 0.578 | 0.555 | 0.547 | 0.547 | 0.570 | −0.024 | 0.975 |
| Fungi | *Fusarium oxysporum* | 3,903 | 0.572 | 0.574 | 0.575 | 0.574 | 0.586 | −0.012 | 0.989 |
| Fungi | *Kluyveromyces lactis* | 2,896 | 0.667 | 0.706 | 0.728 | 0.726 | 0.743 | −0.017 | 0.985 |
| Fungi | *Neurospora crassa* | 5,074 | 0.669 | 0.670 | 0.630 | 0.627 | 0.664 | −0.037 | 0.982 |
| Fungi | *Saccharomyces cerevisiae* | 5,777 | 0.604 | 0.673 | 0.689 | 0.686 | 0.709 | −0.024 | 0.982 |
| Fungi | *Schizosaccharomyces pombe* | 4,516 | 0.573 | 0.616 | 0.653 | 0.655 | 0.674 | −0.019 | 0.984 |
| Archaea | *Archaeoglobus fulgidus* DSM 4304 | 895 | 0.431 | 0.264 | 0.558 | 0.556 | 0.563 | −0.006 | 0.994 |
| Archaea | *Archaeoglobus profundus* DSM 5631 | 903 | 0.486 | 0.307 | 0.595 | 0.598 | 0.610 | −0.011 | 0.996 |
| Archaea | *Ferroglobus placidus* DSM 10642 | 1,028 | 0.394 | 0.297 | 0.513 | 0.513 | 0.528 | −0.016 | 0.995 |
| Archaea | *Haloferax volcanii* DS2 | 1,822 | 0.258 | 0.030 | 0.438 | 0.449 | 0.472 | −0.023 | 0.991 |
| Archaea | *Methanocaldococcus jannaschii* DSM 2661 | 714 | 0.331 | 0.361 | 0.583 | 0.585 | 0.609 | −0.025 | 0.992 |
| Archaea | *Methanopyrus kandleri* AV19 | 1,125 | 0.190 | 0.091 | 0.560 | 0.577 | 0.594 | −0.017 | 0.993 |
| Archaea | *Methanosarcina mazei* Go1 | 1,062 | 0.366 | 0.252 | 0.512 | 0.506 | 0.535 | −0.030 | 0.992 |
| Archaea | *Methanothermobacter marburgensis* str. Marburg | 985 | 0.510 | 0.039 | 0.653 | 0.654 | 0.665 | −0.011 | 0.993 |
| Archaea | *Natrialba magadii* ATCC 43099 | 1,561 | 0.355 | 0.109 | 0.322 | 0.328 | 0.354 | −0.025 | 0.988 |
| Archaea | *Nitrosopumilus maritimus* SCM1 | 1,350 | 0.205 | 0.135 | 0.526 | 0.521 | 0.546 | −0.025 | 0.991 |
| Archaea | *Pyrococcus abyssi* GE5 | 674 | 0.453 | 0.203 | 0.453 | 0.460 | 0.488 | −0.028 | 0.989 |
| Archaea | *Sulfolobus acidocaldarius* DSM 639 | 1,151 | 0.322 | 0.058 | 0.414 | 0.414 | 0.449 | −0.035 | 0.985 |
| Archaea | *Thermococcus gammatolerans* EJ3 | 973 | 0.493 | 0.155 | 0.572 | 0.570 | 0.571 | −0.001 | 0.996 |
| Archaea | *Thermoplasma acidophilum* DSM 1728 | 563 | 0.369 | 0.213 | 0.492 | 0.500 | 0.515 | −0.016 | 0.990 |
| Archaea | *Thermoplasma volcanium* GSS1 | 676 | 0.265 | 0.242 | 0.500 | 0.503 | 0.510 | −0.007 | 0.993 |
| Archaea | *Thermoproteus tenax* Kra 1 | 410 | −0.008 | −0.014 | 0.233 | 0.234 | 0.257 | −0.022 | 0.991 |

Complete per-species out-of-sample LOO performance for all 47 held-out non-bacterial proteomes (237,888 quantified proteins). CAI and tAI match Table 2 baselines; LOO 61p and LOO K=10 report strict held-out Spearman $\rho$ from de novo $N - 1$ DE retraining (seed = 42, tol = $10^{-4}$; within-fold K-Means centroids for K=10); Full K=10 reports full-clade $M = 10$ consensus K=10 accuracy; Δ(LOO−Full) gives LOO K=10 minus Full K=10; Vec $\rho$ gives Spearman correlation between the fold's 61-codon LOO vector and full-clade $M = 10$ consensus weights.

#### S3. tRNA Gene Annotation Pipeline

Genomic tRNA gene complements were annotated across 8,801 RefSeq entries spanning bacteria ($n = 7,026$), archaea ($n = 436$), and eukaryotes ($n = 1,339$) using tRNAscan-SE 2.0 (19) with domain-appropriate search modes: -B for Bacteria, -A for Archaea, and -E for Eukaryotes. For each entry, reference or representative genome assemblies were obtained from NCBI RefSeq (40) and scanned using 6 threads per genome. All predictions were parsed and filtered against a strict Infernal covariance model threshold of $\geq 50.0$ bit-scores (44) to eliminate low-confidence annotations. Predictions flagged as pseudogenes or containing undetermined anticodons were excluded from downstream analysis.

For the out-of-sample tRNA orthogonality benchmark (Table 3), removing 255 assemblies overlapping the 347-species cPEI training corpus (200 bacteria, 16 archaea, 9 fungi, 16 metazoans, and 14 plants), 54 unicellular protist ("protozoa") genomes belonging to eukaryotic lineages outside the five modeled cPEI clades (Apicomplexa, Kinetoplastida, Ciliophora, Metamonada, and Amoebozoa), and 2 quality-control failures (1 zero-tRNA assembly and 1 malformed entry) yielded a strictly unseen cross-domain validation cohort of 8,490 quality-filtered genomes (6,826 Bacteria, 420 Archaea, 127 Fungi, 969 Metazoa, and 148 Plants).

#### S4. tRNA Gene Copy Number Capping for Baseline Indices

cPEI does not use tRNA gene copy numbers at any stage of its optimization — its 61 codon weights are learned directly from protein abundance data (§2.2). However, the classical baseline indices against which cPEI is benchmarked (tAI, stAI, gtAI) all require tRNA gene copy numbers as input. Eukaryotic genomes — particularly mammals — are frequently plagued by short interspersed nuclear elements (SINEs), such as Alu repeats, that structurally mimic tRNAs and artificially inflate genomic counts. These elements are evolutionary derivatives of 7SL RNA and contain tRNA-like internal RNA Polymerase III A and B box promoter structures, causing tRNA gene prediction algorithms to misclassify them as functional tRNA loci (24). To ensure fair head-to-head comparisons, these tRNA-dependent baselines were computed on curated copy numbers rather than raw, artifact-inflated counts.

**Static hard-cap at 40 gene copies.** All eukaryotic per-anticodon tRNA gene copy numbers were clipped to a maximum of 40 prior to computing tAI, stAI, and gtAI baseline scores. This threshold directly adopts the 40-copy per-anticodon ceiling established by Chan and Lowe in the tRNAscan-SE 2.0 EukHighConfidenceFilter and GtRNAdb (19, 25), which iteratively elevates the isotype bit-score cutoff (from 71 up to 95 bits) whenever an anticodon family exceeds 40 copies to purge tRNA-derived SINE retrotransposons that survive standard 50-bit covariance filters (and can still leak through bit-score filters alone in non-model mammalian assemblies). Validation studies combining demethylase-assisted tRNA-seq (ARM-seq and DM-tRNA-seq), ENCODE RNA Polymerase III ChIP-seq, and cross-tissue chromatin profiling demonstrate that total anticodon copy number is significantly anti-correlated with individual tRNA gene activity ($P < 1 \times 10^{-4}$), with roughly a quarter of high-confidence mammalian tRNA genes constitutively silent across tissues and extra copies in hyper-expanded anticodon families predominantly silent or processed into short tRNA-derived fragments rather than mature elongator tRNAs (19, 25, 28). Because tRNA-derived SINE repeats are absent in bacteria and archaea—and tRNAscan-SE 2.0 explicitly excludes prokaryotes from high-confidence copy-number filtering (19)—prokaryotic genomes are evaluated using raw uncapped counts, while the static cap of 40 (and dynamic IQR capping as a sensitivity check) is applied to eukaryotic genomes both for the baseline indices and for the tRNA orthogonality benchmark (Table 3; Tables S4a–S4b).

**Michaelis-Menten saturation transform (alternative validation).** As an independent validation of the capping strategy, a biologically grounded Michaelis-Menten saturation transform (45) was also implemented: $v_i = \mathrm{tGCN}_i / (K_m + \mathrm{tGCN}_i)$, where $\mathrm{tGCN}_i$ is the raw tRNA gene copy number for anticodon $i$ and $K_m$ is the half-maximal effective concentration. In this formulation, $K_m$ was not set *a priori* but was included as an additional free parameter in the gtAI optimization, allowing it to be empirically learned alongside the wobble penalty parameters for each species. This approach is motivated by the biophysics of tRNA-ribosome accommodation: elongation speed does not scale linearly with tRNA abundance indefinitely, but saturates analogously to $V_{max}$ under rate-limiting ribosomal accommodation kinetics (55). The static cap=40 and Michaelis-Menten approaches produced concordant baseline rankings, confirming that the head-to-head benchmark results are robust to the choice of capping method.

**Table S4a. Extended Per-Organism Cognate tRNA Orthogonality Benchmark (n = 8,490 Out-of-Sample; n = 347 Training)**

| Clade | OOS K=10 (cap=40) | OOS 61-param (cap=40) | OOS K=10 (Dynamic IQR) | In-Sample 61-param (cap=40) |
| --- | --- | --- | --- | --- |
| Bacteria (raw, n=6,826 / 300) | 0.140 ± 0.087 | 0.139 ± 0.089 | 0.140 ± 0.087 | 0.193 ± 0.095 |
| Archaea (raw, n=420 / 16) | 0.170 ± 0.043 | 0.154 ± 0.044 | 0.170 ± 0.043 | 0.160 ± 0.032 |
| Fungi (n=127 / 7) | 0.148 ± 0.113 | 0.138 ± 0.111 | 0.148 ± 0.113 | 0.194 ± 0.086 |
| Metazoa (n=969 / 10) | 0.217 ± 0.114 | 0.216 ± 0.111 | 0.236 ± 0.101 | 0.235 ± 0.095 |
| Plants (n=148 / 14) | 0.165 ± 0.057 | 0.170 ± 0.058 | 0.165 ± 0.056 | 0.182 ± 0.040 |
| **Clade-Balanced Mean** | **0.168 ± 0.083** | **0.164 ± 0.082** | **0.172 ± 0.080** | **0.193 ± 0.070** |

Extended per-organism Spearman rank correlations (mean ± SD across species) comparing the canonical $K = 10$ Universal Gearbox and unconstrained 61-parameter cPEI weights against each organism’s 61-codon Watson–Crick cognate tRNA gene copy number vector across the strictly out-of-sample RefSeq validation cohort (OOS; $n = 8,490$ genomes) and the cPEI training corpus (In-Sample; $n = 347$ species). Parenthetical sample sizes ($n$) list OOS / In-Sample species per clade. Prokaryotes (Bacteria and Archaea) use raw uncapped tRNA gene counts; eukaryotes are shown under both the GtRNAdb static hard cap (cap = 40) and dynamic interquartile-range capping ($\max(15, Q3 + 3 \cdot IQR)$), extending Main Table 3. Because geometric-mean cPEI is rank-invariant under constant multiplicative weight scaling, these cognate tRNA correlations are identical under unpinned ($0.966 \rightarrow 0.089$) and Tier-1-normalized ($1.000 \rightarrow 0.092$) canonical $K=10$ weights.

**Table S4b. Clade-Centroid Cognate tRNA Sensitivity Check Across K = 10 and 61-Parameter Weights**

| Clade | OOS K=10 ρ (p) | OOS 61-param ρ (p) | In-Sample K=10 ρ (p) | In-Sample 61-param ρ (p) |
| --- | --- | --- | --- | --- |
| Bacteria (raw) | 0.234 (0.069) | 0.234 (0.069) | 0.240 (0.062) | 0.246 (0.056) |
| Archaea (raw) | 0.177 (0.173) | 0.182 (0.160) | 0.202 (0.118) | 0.210 (0.105) |
| Fungi (cap=40) | 0.243 (0.059) | 0.228 (0.077) | 0.275 (0.032) | 0.259 (0.044) |
| Metazoa (cap=40) | 0.328 (0.010) | 0.323 (0.011) | 0.265 (0.039) | 0.258 (0.044) |
| Plants (cap=40) | 0.181 (0.162) | 0.187 (0.149) | 0.200 (0.122) | 0.207 (0.110) |
| **Clade-Balanced Mean** | **0.233 (—)** | **0.231 (—)** | **0.236 (—)** | **0.236 (—)** |

Clade-centroid sensitivity check reporting Spearman rank correlations ($\rho$, with two-sided p-values in parentheses across $N = 61$ sense codons) between each clade’s clade-averaged 61-codon cognate tRNA vector and its clade-specific $K = 10$ or unconstrained 61-parameter cPEI weight vector across the out-of-sample (OOS) and training (In-Sample) cohorts. Prokaryotes use raw uncapped counts and eukaryotes use static hard capping (cap = 40); Clade-Balanced Mean reports the unweighted mean $\rho$ across all five clades.

#### S5. Baseline Index Computation

The legacy indices used for benchmarking were computed as follows:

• **CAI** (Sharp & Li, 1987) (12): Computed using a reference set derived from the top 5% most abundant PaxDB proteins for each organism. Codon weights were calculated as the relative synonymous codon usage (RSCU) of the reference set, normalized to the maximum within each amino acid family.

• **tAI (dos Reis *et al.*, 2004) (14):** Computed from curated tRNAscan-SE 2.0 gene copy numbers (§S4; raw prokaryotic counts and capped eukaryotic counts, cap = 40) using the canonical wobble penalties ($s_{IU} = 0.0$, $s_{IC} = 0.28$, $s_{IA} = 0.9999$, $s_{GU} = 0.41$, $s_{UG} = 0.68$), restricting prokaryotic A→I wobble pairing to $tRNA^{Arg}(ACG)$. Raw absolute weights $W_i = \sum_j (1 - s_{ij}) \cdot tGCN_j$ were calculated under standard codon–anticodon pairing rules, with any zero-weight sense codon imputed to the geometric mean of positive $W_i$ codons before normalization $w_i = W_i / \max_j(W_j)$.

• **stAI** (Sabi & Tuller, 2014) (16): The species-specific tAI, computed by optimizing the *s*-value wobble penalties via L-BFGS-B with 20 random restarts against each organism's Directional Codon Bias Score (DCBS).

• **gtAI** (Anwar et al., 2023) (17): Wobble penalties were optimized via DE to maximize correlation with species-specific RSCU, using capped tRNA gene copy numbers.

All comparisons between cPEI and legacy indices were computed on exactly matched gene sets — only genes possessing both a valid CDS and a PaxDB iBAQ abundance measurement were included — to ensure strictly fair head-to-head evaluation.

#### S6. Complete Clade-Specific K=10 Codon Wiring Maps (Tables S6a–S6e)

The complete canonical ten-tier cPEI codon wiring tables relocated from §3.5 of the main manuscript are archived below for all five clades: Bacteria (Table S6a, 300 species), Fungi (Table S6b, 7 species), Metazoa (Table S6c, 10 species), Plants (Table S6d, 14 species), and Archaea (Table S6e, 16 species). Each table lists the exact codons assigned to Tiers 1–10 (matching main text Figures 5 and 6) alongside the mechanistic literature rationale and empirical cPEI classification; reference numbers correspond directly to the main manuscript bibliography (1–106).

##### Table S6a. $cPEI_{Bac}$ Efficiency Classes (K = 10 Canonical — Bacteria, n = 300 species)

| Tier | Codons | Biological Description (Mechanistic Rationale) |
| --- | --- | --- |
| **Tier 1** | GAA (Glu), GAU (Asp), GAC (Asp) | Maximum-efficiency bacterial translation. GAA exploits hypermodified $mnm^5s^2U_{34}$ wobble restriction that stabilizes anticodon stacking (51, 74), while constitutive queuosine ($Q_{34}$) places aspartate GAU into Tier 1 alongside cognate GAC (70), paired with crisp Watson–Crick decoding (55, 60). |
| **Tier 2** | GGU (Gly), AAC (Asn), CGU (Arg) | Elite cognate and TadA-edited decoding. GGU utilizes exceptionally concentrated glycine tRNA isoacceptors (60), constitutive $Q_{34}$ boosts asparagine AAC (70), and bacterial TadA $A_{34} \rightarrow I_{34}$ editing (acting solely on arginine) places $I_{34}$:U-paired CGU in Tier 2 (47). |
| **Tier 3** | CCA (Pro), GAG (Glu), GUA (Val), AAG (Lys), GUU (Val) | $cmo^5U_{34}$-expanded and $s^2U$-tuned rapid elongation. $cmo^5U_{34}$ wobble lifts A-ending CCA (Pro), GUA (Val), and U-ending GUU into Tier 3 (49, 50), while $s^2U$-modified tRNAs maintain fast decoding for GAG and AAG (51, 74). |
| **Tier 4** | GGC (Gly), GCU (Ala), AAA (Lys), CCG (Pro), GCA (Ala), CAC (His), ACU (Thr), CCU (Pro) | Cognate glycine, $cmo^5U_{34}$ four-fold box parity, and proline/threonine/alanine efficiency. Cognate GGC joins $cmo^5U_{34}$- and bacterial $tRNA^{Pro}$(CGG)-elevated CCG and CCU alongside cognate GCA and $cmo^5U_{34}/G_{34}$:U-decoded GCU and ACU, constitutive $Q_{34}$-tuned histidine CAC (70), and $s^2U$-modified AAA (49–51, 55, 60). |
| **Tier 5** | UCA (Ser), UCU (Ser), GGA (Gly), AAU (Asn), GCC (Ala), ACA (Thr), UUC (Phe), CAU (His), ACC (Thr), UAC (Tyr) | AT-rich pyrimidine/adenine $cmo^5U_{34}$ convergence and $Q_{34}$ wobble. Features A/U-ending four-fold box codons UCU, UCA, and ACA alongside C-ending partners GCC and ACC, $cmo^5U_{34}$-decoded GGA (49, 50), moderate UUC, and constitutive $Q_{34}$-modified AAU, CAU, and UAC (70). |
| **Tier 6** | GCG (Ala), CAA (Gln), UCC (Ser), GUG (Val), AUC (Ile), GUC (Val), AGA (Arg), CAG (Gln) | Intermediate modified-wobble and C/G-ending transition. Combines C/G-ending four-fold box partners (GCG, GUG, GUC) with $mnm^5s^2U$-modified CAA/CAG (and cognate $tRNA^{Gln}$(CUG)), $mnm^5U$-modified AGA (51, 74), UCC, and standard cognate AUC (60). |
| **Tier 7** | AUU (Ile), AGC (Ser), AUG (Met), ACG (Thr), UGC (Cys), GGG (Gly), UCG (Ser) | Lower-efficiency accommodations and elongator methionine. Groups wobble- and context-sensitive accommodations across ACG, AUU, AGC, UGC, and UCG (56, 57), scarce GGG pools (60), and internal elongator AUG reflecting scarce elongator $tRNA^{Met}$ pools outside initiation (15, 19, 60). |
| **Tier 8** | UGU (Cys), CUG (Leu), UUA (Leu), CGC (Arg), CUU (Leu), UUG (Leu), UAU (Tyr), AGU (Ser), CCC (Pro) | Pre-bottleneck leucine cluster, pyrimidine wobbles, and proline/arginine restriction. Gathers four slow bacterial leucine codons (CUG, CUU, UUA, UUG) across diverse AT-rich genomes (60), TadA-edited $I_{34}$:C arginine CGC (47), slow proline CCC (49, 50), and wobble-decoded UAU, AGU, and UGU (56, 57). |
| **Tier 9** | UUU (Phe), CUC (Leu), CUA (Leu), UGG (Trp) | Strong accommodation and rare-pool slowdown. Combines phenylalanine UUU (incurring reversible $G_{34}$:U accommodation excursions; 56, 57), scarce leucine isoacceptors CUC and CUA (60), and single-tRNA tryptophan UGG (15). |
| **Tier 10** | CGA (Arg), CGG (Arg), AUA (Ile), AGG (Arg) | Deep bacterial stalling bottleneck. Isolates four canonical ribosome-stalling codons: lysidine ($k^2C_{34}$)-decoded isoleucine AUA (preventing initiation-codon misreading; 61), purine–purine $I_{34}$:A clashing CGA compounded by CpG structure (47, 58), GC-hairpin roadblock CGG (58), and scarce arginine AGG (60). |

Complete K = 10 codon-to-tier wiring map ($\pi_{Bac}$) and mechanistic biological rationales for Bacteria (n = 300 training species; Main Figures 5–6). Tiers 1–10 are ordered strictly by descending universal weight ($w_1 = 0.966$ down to $w_{10} = 0.089$; Supplementary Table S8a). Parenthetical three-letter codes denote the encoded amino acid; numeric citations in parentheses correspond to Main Manuscript References (1–106).

#### Table S6b. $cPEI_{Fun}$ Efficiency Classes (K = 10 Canonical — Fungi, n = 7 species)

| Tier | Codons | Biological Description (Mechanistic Rationale) |
| --- | --- | --- |
| **Tier 1** | GGU (Gly), GCC (Ala), GGC (Gly), GCU (Ala), AAG (Lys) | Elite fungal efficiency uniting gBGC-enriched alanine/glycine codons and lysine decoding. GCC reaches Tier 1 via fungal GC-biased gene conversion and abundant ADAT-edited $I_{34}$:C decoding alongside $I_{34}$:U-paired GCU (Ala; 4, 8, 62, 78), joined by abundant $tRNA^{Gly}$(GCC) decoding GGC and GGU (Gly; 60), and high-copy cognate $tRNA^{Lys}$(CUU) plus Elongator $mcm^5s^2U$-modified AAG (Lys; 6, 75, 83). |
| **Tier 2** | GUC (Val), CCU (Pro), GAG (Glu), GUU (Val) | Optimal valine, proline, and glutamate elongation. Features ADAT-edited $I_{34}$:U GUU and $I_{34}$:C GUC alongside $I_{34}$:U-decoded CCU (Pro; 62) and glutamate GAG decoded at near-maximal efficiency by abundant cognate $tRNA^{Glu}$(CUC) and $mcm^5s^2U$-modified wobble pools (51, 75). |
| **Tier 3** | CAA (Gln), ACC (Thr), UUA (Leu), CCC (Pro), AUC (Ile), GUG (Val), CGU (Arg) | Optimal wobble-modified and ADAT-edited elongation. Combines $mcm^5s^2U$-decoded CAA (Gln) and Elongator-modified ($ncm^5Um/mcm^5U$) UUA (Leu) serviced by an expanded fungal $tRNA^{Leu}$(UAA) pool (51, 75), ADAT-edited $I_{34}$:U CGU (Arg), $I_{34}$:C partners ACC (Thr), AUC (Ile), and CCC (Pro) (62), and cognate GUG (Val). |
| **Tier 4** | GAC (Asp), GGA (Gly), CAC (His), AAC (Asn), ACU (Thr), AUU (Ile), GAU (Asp) | Moderate-fast cognate and $I_{34}$:U/$G_{34}$:U pool. Combines ADAT $I_{34}$:U wobble codons ACU and AUU (62) with cognate $G_{34}$:C (GAC, CAC, AAC), $G_{34}$:U (GAU), and Elongator $mcm^5U$-decoded GGA (Gly; 60, 75). |
| **Tier 5** | CAG (Gln), AGA (Arg), GAA (Glu), UUC (Phe), UAC (Tyr), CUC (Leu), CCA (Pro), UUG (Leu) | Balanced middle. Transitional codons mediating intermediate elongation across cognate UUC and UAC, low-to-moderate leucine tRNA isoacceptors (CUC, UUG; 60, 62), and Elongator-modified $U_{34}$ / cognate-decoded GAA, CAG, AGA, and CCA (51, 75). |
| **Tier 6** | GUA (Val), GCG (Ala), CGC (Arg), AAA (Lys), GGG (Gly), UCC (Ser), AAU (Asn), UCU (Ser) | Mixed wobble and lower-efficiency tier. Aggregates lower-efficiency wobble and purine-ending partners (AAA, AAU, GUA, GCG, CGC, GGG) alongside serine codons UCC and UCU (62). |
| **Tier 7** | UAU (Tyr), CUG (Leu), CAU (His), UGC (Cys), AGC (Ser) | CUG sparsity/reassignment and pyrimidine/cysteine slowdowns. Features CUG—consistent with sparse usage across standard fungi and Tier 8 placement across non-fungal clades, alongside evolutionary avoidance of its ambiguous serine reassignment in *Candida* CTG-clade yeasts established by RBP1 reporter sequencing and mass spectrometry (79), *in vivo* tRNA charging with ≈3% leucine mischarging via URA3 genetic rescue (80), and comparative genomics showing widespread CUG purging (81, 82). Also includes CAU, UAU, AGC, and UGC. |
| **Tier 8** | GCA (Ala), UUU (Phe), UGG (Trp), ACG (Thr), AGU (Ser), CUU (Leu), UCG (Ser), UGU (Cys), UCA (Ser) | Lower-abundance slow tier. Groups underrepresented codons including single-tRNA UGG (Trp; 15), $G_{34}$:U accommodation-delayed UUU (Phe; 56, 57), GCA, ACG, CUU, UCA, UCG, AGU, and UGU. |
| **Tier 9** | ACA (Thr), CUA (Leu), AUG (Met), CCG (Pro), AGG (Arg) | Pre-bottleneck pausing. Heavily suppressed pausing codons including CUA (slow $I_{34}$:A purine–purine wobble; 62), internal elongator AUG reflecting scarce non-initiator $tRNA^{Met}$ pools (19), ACA, CCG, and AGG (60). |
| **Tier 10** | AUA (Ile), CGA (Arg), CGG (Arg) | Arginine-dominated bottlenecks. The strongest translational bottlenecks in fungi: CGA triggers Ribosome-associated Quality Control (RQC) via inefficient $I_{34}$:A wobble in the absence of a dedicated cognate tRNA (62–65); CGG forms stable localized mRNA secondary structures (58); and AUA suffers weak $I_{34}$:A wobble (62). |

Complete K = 10 codon-to-tier wiring map ($\pi_{Fun}$) and mechanistic biological rationales for Fungi (n = 7 training species; Main Figures 5–6). Tiers 1–10 are ordered strictly by descending universal weight ($w_1 = 0.966$ down to $w_{10} = 0.089$; Supplementary Table S8a). Parenthetical three-letter codes denote the encoded amino acid; numeric citations in parentheses correspond to Main Manuscript References (1–106).

##### Table S6c. $cPEI_{Met}$ Efficiency Classes (K = 10 Canonical — Metazoa, n = 10 species)

| Tier | Codons | Biological Description (Mechanistic Rationale) |
| --- | --- | --- |
| **Tier 1** | GGA (Gly), AAG (Lys), GGU (Gly), GCU (Ala) | Elite metazoan efficiency combining Elongator modifications, cognate lysine, and ADAT wobble. Elongator-modified $mcm^5U_{34}$ optimizes GGA (Gly) while abundant cognate $tRNA^{Lys}$(CUU) and $mcm^5s^2U$-modified pools optimize AAG (Lys) for peak efficiency (6, 75, 83), joined by abundant $tRNA^{Gly}$(GCC)-decoded GGU (Gly; 60) and ADAT-edited $I_{34}$:U GCU (Ala; 62). |
| **Tier 2** | CGU (Arg), GUU (Val), GAU (Asp), GCG (Ala) | ADAT-edited wobbles, queuosine-tuned aspartate, and stable GCG. Features optimal $I_{34}$:U ADAT wobble on CGU (Arg) and GUU (Val; 62), salvage-obtained queuosine $Q_{34}$:U decoding on GAU (Asp; 72, 73), and thermodynamically stable Watson–Crick $C_{34}$:G decoding for GCG (Ala; 15, 55). |
| **Tier 3** | GUA (Val), GCC (Ala), GUC (Val), AAC (Asn), AUC (Ile), GGC (Gly) | ADAT $I_{34}$:C tuning block and cognate pyrimidine/glycine elongation. Centers on metazoan ADAT $A_{34} \rightarrow I_{34}$ editing for $I_{34}$:C (GCC, GUC, AUC) alongside valine GUA (62), $Q_{34}$-modified asparagine AAC (71, 73), and abundant cognate $G_{34}$:C GGC (Gly). |
| **Tier 4** | AUU (Ile), UUC (Phe), GAC (Asp), GUG (Val), GCA (Ala), UAC (Tyr) | Upper-mid ADAT $I_{34}$:U, Watson–Crick, and $Q_{34}$-tuned pacing. Combines ADAT-edited $I_{34}$:U AUU (62) with cognate Watson–Crick pairs (GCA, UUC, GAC, GUG) and salvage $Q_{34}$-substrate UAC (70, 71, 73). |
| **Tier 5** | ACC (Thr), CCA (Pro), AAA (Lys), GAA (Glu), UAU (Tyr), CAG (Gln), GAG (Glu) | Elongator-modified $U_{34}$ purines, cognate $C_{34}$:G, and intermediate pacing. Groups $mcm^5s^2U$-tuned AAA and GAA alongside abundant cognate GAG and CAG, Elongator-modified proline CCA (51, 75, 83), ADAT-edited $I_{34}$:C ACC (62), and $G_{34}$:U-paired UAU (Tyr). |
| **Tier 6** | CUU (Leu), ACA (Thr), ACU (Thr), AUG (Met), UGG (Trp), CGC (Arg) | Mid-range ADAT wobbles, CGC, and single-codon bottlenecks. Transitions into slower decoding across ADAT $I_{34}$ partners (ACU, CUU, CGC, ACA; 62) alongside single-isoacceptor tryptophan UGG (15) and internal elongator methionine AUG reflecting scarce non-initiator pools (19). |
| **Tier 7** | CCU (Pro), GGG (Gly), CGA (Arg), UUG (Leu), AAU (Asn), UCG (Ser) | Transitional slow tier. Groups codons lacking abundant cognate tRNAs and requiring longer ribosomal accommodation (CCU, GGG, UUG, AAU, UCG; 56, 57), alongside arginine CGA suffering weak $I_{34}$:A wobble (62, separating sharply from faster arginine codons in Tier 2). |
| **Tier 8** | ACG (Thr), UUU (Phe), AGA (Arg), CAA (Gln), CUA (Leu), UCU (Ser), CUC (Leu), CGG (Arg), CUG (Leu), CCG (Pro) | CpG dinucleotide suppression and slow CUG/pyrimidine pools. Enriched for CpG-containing codons (ACG, CCG, CGG) globally suppressed across vertebrates by methylation–deamination (13) and innate ZAP antiviral CG-RNA degradation (84). Includes UUU (G:U wobble accommodation excursion; 56, 57), CUC, CUA, UCU, AGA, CAA, and CUG—which stays at Tier 8 in the multi-species Metazoa consensus despite abundant vertebrate usage due to cross-lineage usage divergence between mammals and invertebrates (8). |
| **Tier 9** | CCC (Pro), AUA (Ile), CAU (His), UCC (Ser), CAC (His), UUA (Leu) | Severe physiological brake. Highly inefficient pausing codons: AUA relies on the weakest $I_{34}$:A purine–purine wobble (62), while CAC and CAU—despite being $Q_{34}$ substrates—remain slow across tissue- and nutrition-dependent $Q_{34}$ salvage regimes (70, 72, 73), joined by CCC, UCC, and UUA. |
| **Tier 10** | AGG (Arg), UCA (Ser), AGC (Ser), UGC (Cys), AGU (Ser), UGU (Cys) | Absolute physiological bottlenecks. Profound translational stalls concentrated on serine (AGC, AGU, UCA), cysteine (UGC, UGU—rate-limited by sulfur availability and tRNA thiolation as a metabolic sensor; 86), and arginine AGG, which remains strongly disfavored in highly expressed metazoan genes despite moderate genomic tRNA copy numbers (8). |

Complete K = 10 codon-to-tier wiring map ($\pi_{Met}$) and mechanistic biological rationales for Metazoa (n = 10 training species; Main Figures 5–6). Tiers 1–10 are ordered strictly by descending universal weight ($w_1 = 0.966$ down to $w_{10} = 0.089$; Supplementary Table S8a). Parenthetical three-letter codes denote the encoded amino acid; numeric citations in parentheses correspond to Main Manuscript References (1–106).

##### Table S6d. $cPEI_{Pla}$ Efficiency Classes (K = 10 Canonical — Plants, n = 14 species)

| Tier | Codons | Biological Description (Mechanistic Rationale) |
| --- | --- | --- |
| **Tier 1** | GCU (Ala), AUU (Ile) | Peak plant ADAT-edited elongation. Driven by optimal $I_{34}$:U wobble geometries at GCU (Ala) and AUU (Ile) established by eukaryotic ADAT2/3 $A_{34} \rightarrow I_{34}$ editing (52, 62). |

| Tier | Codons | Biological Description (Mechanistic Rationale) |
| --- | --- | --- |
| **Tier 2** | AAG (Lys), GGA (Gly), GGU (Gly) | Optimal lysine and glycine elongation. Combines abundant cognate Watson–Crick $C_{34}$:G pairing for AAG (55, 60) with Elongator $mcm^5U$-modified GGA (75) and abundant cognate/$G_{34}$:U-decoded GGU (60). |
| **Tier 3** | ACU (Thr), CGU (Arg), GUU (Val) | Fast ADAT $I_{34}$:U and plant $A_{34}$:U wobble cohort. Combines high-efficiency ADAT-edited $I_{34}$:U wobble pairs on ACU (Thr) and GUU (Val; 62) with CGU (Arg), decoded via direct $A_{34}$:U pairing by plant cytoplasmic $tRNA^{Arg}$(ACG), which uniquely retains unedited $A_{34}$ (87). |
| **Tier 4** | ACC (Thr), AUC (Ile), CCC (Pro), UCG (Ser) | ADAT $I_{34}$:C and strict $C_{34}$ pacing tier. Features $I_{34}$:C wobbles (ACC, AUC, and proline CCC; 62) alongside strict $C_{34}$ Watson–Crick pairing for UCG (Ser). |
| **Tier 5** | GUC (Val), UAC (Tyr), GGC (Gly), GCA (Ala) | Mixed $I_{34}$:C and cognate $G_{34}$:C/$U_{34}$ convergence. Pairs ADAT $I_{34}$:C valine GUC (62) with abundant cognate alanine GCA ($tRNA^{Ala}$(UGC)), glycine GGC (60), and tyrosine UAC (71). |
| **Tier 6** | GUG (Val), GAC (Asp), CGC (Arg), CUU (Leu), GAG (Glu), CCA (Pro), UCC (Ser), CCU (Pro), UAU (Tyr), GCG (Ala), UUC (Phe), AAC (Asn) | The plant mixed-modification plateau. Broad intermediate convergence across $I_{34}$-expanded codons (CUU, CCA, CCU, UCC; 62), unedited-$A_{34}$/$G_{34}$-decoded CGC (87), cognate/$mcm^5s^2U$-tuned GAG (51, 75), GCG, GUG, and standard $G_{34}$ partners (GAC, UUC, AAC, UAU). |
| **Tier 7** | GAU (Asp), CAG (Gln), ACA (Thr), CUC (Leu), UCU (Ser), AAA (Lys), GAA (Glu), GCC (Ala) | Plant relaxed-wobble, $mcm^5s^2U$, and alanine pacing. Features relaxed plant wobble decoding on ACA and CUC—consistent with biolistic plastid knockouts showing slower single-tRNA superwobbling in threonine and leucine boxes (30)—alongside $mcm^5s^2U$-constrained purines (AAA, GAA; 51, 75), cognate CAG, UCU, GAU, and ADAT $I_{34}$:C-decoded alanine GCC (8, 62). |
| **Tier 8** | CCG (Pro), UUU (Phe), GUA (Val), GGG (Gly), CUG (Leu), UCA (Ser), ACG (Thr), AAU (Asn) | Slow CUG, G:U accommodation, and lower-efficiency plant pools. CUG sits in Tier 8 in plants despite moderate cognate $tRNA^{Leu}$(CAG) copy numbers, reflecting low usage in highly expressed plant genes rather than codon reassignment (8), alongside $G_{34}$:U-accommodating UUU and AAU (56, 57) and disfavored G/A/U-ending codons (CCG, GGG, GUA, UCA, ACG). |
| **Tier 9** | AUG (Met), UUG (Leu), CAA (Gln), AGG (Arg), AGC (Ser), CAC (His), AUA (Ile), UGC (Cys), AGA (Arg) | Near-bottleneck regime. Features histidine CAC in land plants (which lack the TGT enzyme and cytoplasmic $Q_{34}$ altogether; 70), sub-optimal purine–purine $I_{34}$:A mismatch on AUA (62), $mcm^5s^2U$-decoded CAA, Elongator-modified AGA, cognate AGG and UUG (51, 75), internal elongator AUG (19), AGC, and UGC. |
| **Tier 10** | UGG (Trp), UUA (Leu), AGU (Ser), CUA (Leu), CGA (Arg), UGU (Cys), CAU (His), CGG (Arg) | Deep structural, CpG, and single-tRNA roadblocks. UGU (Cys) and UGG (Trp) rely on single-tRNA isoacceptors (15); leucine brakes CUA and UUA suffer weak $I_{34}$:A wobble or sparse pools (62); CGA incurs extreme purine–purine $I_{34}$:A clashing (62); CGG combines CpG suppression with GC-rich mRNA secondary-structure stalling (58); and CAU and AGU sit in the slowest tier. |

Complete $K = 10$ codon-to-tier wiring map ($\pi_{Pla}$) and mechanistic biological rationales for Plants ($n = 14$ training species; Main Figures 5–6). Tiers 1–10 are ordered strictly by descending universal weight ($w_1 = 0.966$ down to $w_{10} = 0.089$; Supplementary Table S8a). Parenthetical three-letter codes denote the encoded amino acid; numeric citations in parentheses correspond to Main Manuscript References (1–106).

##### Table S6e. $cPEI_{Arc}$ Efficiency Classes ($K = 10$ Canonical — Archaea, $n = 16$ species)

| Tier | Codons | Biological Description (Mechanistic Rationale) |
| --- | --- | --- |
| **Tier 1** | CAG (Gln), GGU (Gly) | Maximum archaeal efficiency. Unites cognate $tRNA^{Gln}$(CUG)-decoded glutamine CAG (whereas $s^2U_{34}$ thiolation restricts $tRNA^{Gln}$(UUG) away from CAG toward CAA; 51, 76) with thermostable, abundant GC-rich glycine GGU (60, 91) in a domain lacking ADAT $A_{34} \rightarrow I_{34}$ and $Q_{34}$ modifications (29, 47). |
| **Tier 2** | CCA (Pro), AAG (Lys) | High-flux cognate lysine and proline elongation. Drives rapid translation via cognate $tRNA^{Lys}$(CUU) decoding of AAG (while NcsA-thiolated $s^2U_{34}$ restricts $tRNA^{Lys}$(UUU) toward AAA; 51, 76) alongside cognate proline CCA (29). |
| **Tier 3** | GCA (Ala), CCG (Pro), AUG (Met), AAC (Asn) | Thermostable GC-rich and archaeal core-modified efficiency. Combines GC-rich GCA and CCG (91) with cognate AAC and AUG, stabilized across archaeal tRNA folds by archaeosine $G^+15$ in the D-loop and TrmI-installed $m^1I57$ ($m^1A57/58$ precursor; 88–90). |

| Tier | Codons | Biological Description (Mechanistic Rationale) |
| --- | --- | --- |
| **Tier 4** | GAA (Glu), GGA (Gly), GCU (Ala), CCU (Pro), CAA (Gln), GGC (Gly), ACA (Thr), GAG (Glu) | Thiolated purine and thermophilic four-fold box plateau. Pairs $s^2U$-modified purines (GAA, CAA) and cognate GAG (51, 76) with abundant GC-favored alanine/glycine/proline isoacceptors (GCU, GGC, GGA, CCU) and ACA (29, 91). |
| **Tier 5** | GUC (Val), AGA (Arg), ACC (Thr), GAU (Asp) | Intermediate standard wobble convergence. Transitions across C/A/U-ending codons (GUC, ACC, AGA, GAU) decoded in an ADAT- and queuosine-free archaeal system (29, 47). |
| **Tier 6** | GAC (Asp), AUC (Ile), ACU (Thr), GUA (Val), ACG (Thr), GCC (Ala), GUU (Val), CAC (His) | Modified-wobble-free restriction zone. Lacking both queuosine $Q_{34}$ and inosine $I_{34}$, archaea decode GAC, CAC, and AUC via unmodified $G_{34}$:C/U pairings alongside ACU, GUU, GUA, ACG, and GCC (29, 47), with A/U-rich pairs further disfavored under thermophilic selection (91). |
| **Tier 7** | AUA (Ile), AAA (Lys), GCG (Ala), UAC (Tyr), AGU (Ser), GUG (Val), UGU (Cys), AGG (Arg), CAU (His), CCC (Pro), UUC (Phe), AGC (Ser) | Agmatidine-decoded AUA and broad pyrimidine slowing. Defined by archaea-specific decoding of isoleucine AUA via bulky agmatidine ($agm^2C_{34}$; 67–69), alongside NcsA-thiolated AAA (76), unmodified-$G_{34}$-decoded UAC, CAU, AGC, and Watson–Crick UUC (lacking $Q_{34}$; 29, 47), scarce AGG and GCG, and GUG, UGU, CCC, and AGU. |
| **Tier 8** | CUC (Leu), AAU (Asn), UGG (Trp), UCU (Ser), CGC (Arg), AUU (Ile), CUG (Leu), UCA (Ser), UGC (Cys) | Pre-bottleneck pyrimidine/leucine slowdown. Encompasses sparse or ADAT-absent decoders across CUC, CUG, CGC, UCU, UCA, AAU, UGC, UGG, and A/U-rich AUU (destabilized under thermophilic GC selection; 29, 47, 91). |
| **Tier 9** | CUU (Leu), UCC (Ser), UAU (Tyr), UUA (Leu), CGU (Arg), CUA (Leu), UCG (Ser), GGG (Gly), UUG (Leu) | Severe physiological brake and absent-ACG arginine CGU. Groups CGU (which falls seven tiers relative to ADAT-equipped eukaryotes and TadA-equipped bacteria because archaea lack $tRNA^{Arg}$(ACG) and $A_{34} \rightarrow I_{34}$ editing entirely, relying instead on $G_{34}$:U wobble from $tRNA^{Arg}$(GCG); 29, 47) with A/U-rich leucine codons (CUU, UUA, UUG, CUA) and rare C/G pools (UCC, UCG, UAU, GGG; 60, 91). |
| **Tier 10** | CGA (Arg), CGG (Arg), UUU (Phe) | Deep structural and wobble bottleneck. CGA and CGG form rigid GC-rich local mRNA secondary structures that stall elongating ribosomes (58, 59), joined by phenylalanine UUU incurring reversible $G_{34}$:U accommodation excursions (56, 57). |

Complete $K = 10$ codon-to-tier wiring map ($\pi_{Arc}$) and mechanistic biological rationales for Archaea ($n = 16$ training species; Main Figures 5–6). Tiers 1–10 are ordered strictly by descending universal weight ($w_1 = 0.966$ down to $w_{10} = 0.089$; Supplementary Table S8a). Parenthetical three-letter codes denote the encoded amino acid; numeric citations in parentheses correspond to Main Manuscript References (1–106).

#### S7. Efficiency Curve Geometry, Shape Null Controls, and Continuous Dimensionality

##### S7.1 Non-Random Curvature, Parametric Shape Null Controls, and Blind Global Optimization

To test whether the observed asymmetric, slow-tail bottleneck tier spacing reflects genuine proteome selection rather than arbitrary weight spacing, we evaluated the empirical $K=10$ tier weights against four deterministic parametric shape null controls: (i) an evenly spaced arithmetic linear ramp anchored to the empirical endpoints ($0.966 \rightarrow 0.089$ across $K=10$), (ii) a constant fold-change geometric schedule assigning identical logarithmic drops (11.1% per step) across adjacent tiers, (iii) an extreme unanchored linear ramp extending down to a 100× floor ($w_{10} = 0.01$, which over-penalizes slow codons by placing 54.0% of the total logarithmic drop in T9→T10), and (iv) an inverted top-heavy schedule mirroring the bottleneck asymmetry into the fastest tiers. Across $K=3$ through $K=16$, unpinned empirical centroid weights outperform endpoint-matched linear ramps on 14/14 architectures and outperform constant fold-change geometric spacing on 14/14 architectures under clade-balanced 347-species evaluation (Figure S7B). At $K=10$, forcing weights down to $w_{10} = 0.01$ degrades clade-balanced $\rho$ from 0.5465 to 0.5343 (−0.0122; Table S7a), whereas inverting the asymmetry to be top-heavy degrades accuracy to $\rho = 0.5221$.

To exclude finite-sample chance or sorting bias, we evaluated 3 × 50,000 (150,000 total) Monte Carlo null draws against the fixed canonical $K=10$ clade wiring maps (Table S7a): zero out of 50,000 decreasing uniform linear-scale curves ($[0.05, 1.0]$), zero out of 50,000 decreasing log-uniform curves, and zero out of 50,000 tier-size-preserving shuffled codon-to-tier permutations achieved or exceeded canonical $K=10$ clade-balanced $\rho = 0.5465$ (Phipson–Smyth empirical $p = 2.0 \times 10^{-5}$ across all three tests; $z = +8.71$ vs. shuffled wiring). Even more decisively, across 20 blind DE runs initialized randomly on an unsorted logarithmic weight scale $u = \ln w \in [-6.0, 0.0]^{10}$ (a uniform log-scale prior centered on equal fold-changes rather than linear spacing; maxiter=500, popsize=20, tol = $10^{-5}$ plus Nelder–Mead polish), 20/20 clade-balanced seeds converged with spontaneous strict Tier 1 through Tier 10 rank order directly onto the empirical bottleneck curve (clade-balanced $\rho = 0.5466$, $r = 0.9996$; Figure S7A, Table S7a). Finally, to verify that proteome-abundance signals rather than uniform log-scale optimization geometry drive this curvature, we ran paired unconstrained 61-codon log-scale DE optimizations ($\ln w \in [-\ln 100, 0]$) on real vs. 100%-scrambled iBAQ proteomes across all five clades: real proteomes produced bottom-heavy efficiency profiles (mean T7–T10 vs. T1–T4 step-share asymmetry = 1.48×, range 1.31×–1.71×; raw skewness −0.51; mean $\rho = 0.549$), whereas scrambled proteomes collapsed to near-symmetric profiles (0.93×, range 0.80×–1.13×; skewness −0.03; mean $\rho = 0.038$; $n = 5$ clades: log-ratio paired $t = 6.01$, two-sided $p = 0.0039$; raw paired $t = 5.83$, $p = 0.0043$; exact Mann–Whitney $p = 0.0079$; combined 305 vs. 305 normalized log-weight KS $D = 0.184$, $p = 6.6 \times 10^{-5}$; Table S7a).

**Table S7a. Non-Random Curvature, Parametric Shape Null Controls, 150,000 Monte Carlo Tests, Blind Global Optimizations, and Scrambled-Proteome Control**

| Curve / Null Control ($K = 10$) | Clade-Balanced $\rho$ | T9→T10 Log Share (%) | T7→T10 Log Share (%) | Empirical Test / Fit vs. Canonical |
| --- | --- | --- | --- | --- |
| **Canonical K=10 (Emp. Centroids)** | **0.5465** | **31.5%** | **55.8%** | **Reference (r = 1.0000; 10.83× span)** |
| Box-Boundary Linear [1.00 → 0.01] | 0.5343 | 54.0% | 76.6% | Over-penalizes bottom (−0.0122 bal.) |
| Endpoint Linear [0.966 → 0.089] | 0.5446 | 31.0% | 61.0% | Underperforms on K=3–16 sweep |
| Constant Fold-Change (Geometric) | 0.5398 | 11.1% | 33.3% | Underperforms empirical bottlenecks |
| Inverted Top-Heavy Curve | 0.5221 | 5.6% | 20.9% | Degraded (−0.0244 bal.) |
| Null 1: 50,000 Unif. Decreasing [0.05–1] | 0.5344 ± 0.0075 | Varies | Varies | 0/50,000 ≥ obs ($p = 2.0 \times 10^{-5}$) |
| Null 2: 50,000 Log-Unif. Decreasing | 0.5288 ± 0.0118 | 11.1% | 33.3% | 0/50,000 ≥ obs ($p = 2.0 \times 10^{-5}$) |
| Null 3: 50,000 Shuffled Wiring + K10 | 0.0035 ± 0.0623 | 31.5% | 55.8% | 0/50,000 ≥ obs ($z = +8.71$, $p = 2.0 \times 10^{-5}$) |
| Blind DE: 20 Clade-Balanced Seeds | 0.5466 (± <0.0001) | 31.0% | 54.5% | 20/20 mono [1..10]; $r = 0.9996$ |
| Unconstrained 61-Codon DE: Real vs. Scrambled ($n = 5$) | 0.549 vs. 0.038 ($\Delta = +0.511$) | 27.1% vs. 19.2% | 47.5% vs. 39.7% | 1.48× vs. 0.93× ($p = 0.0039$ log-t; 0.0043 raw; KS $p = 6.6 \times 10^{-5}$) |

Head-to-head clade-balanced comparison of the canonical $K=10$ empirical bottleneck profile against fixed linear/geometric schedules, 3 × 50,000 Monte Carlo null draws (reporting mean ± SD and empirical Phipson–Smyth p-values vs. canonical), 20 blind unsorted log-scale DE optimizations (maxiter=500, popsize=20, tol = $10^{-5}$ + Nelder–Mead), and five-clade unconstrained 61-codon log-scale DE optimizations on real vs. 100%-scrambled iBAQ proteomes.

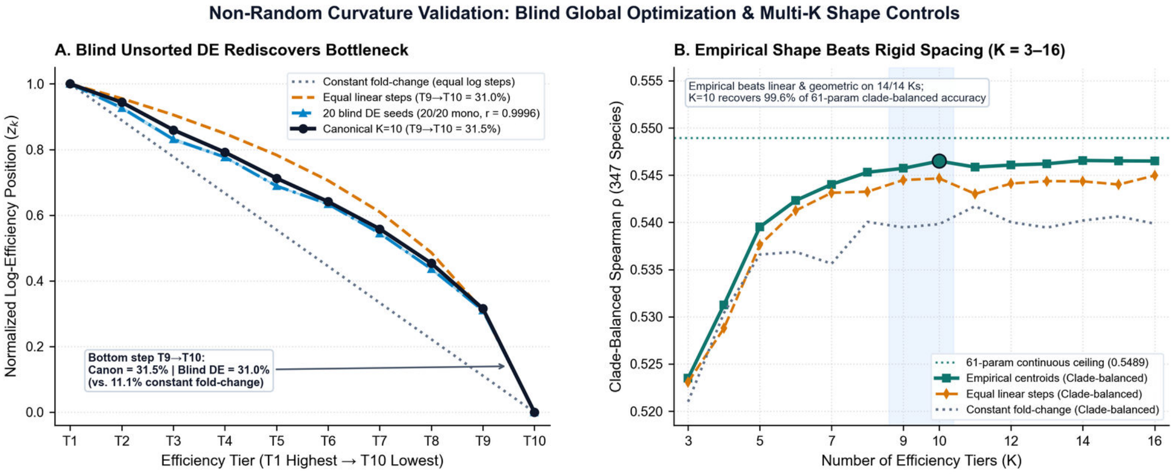



**Figure S7. Non-random curvature validation across 20 blind global DE optimizations and K = 3–16 shape comparisons (all evaluated on clade-balanced 347-species accuracy; 3 × 50,000 random null controls in Table S7a).** (A) Normalized log-efficiency profile $z_k$ across Tiers 1–10 recovered by 20 clade-balanced blind unsorted DE runs relative to canonical K=10 (31.5% terminal T9→T10 drop), endpoint-matched linear steps (31.0%), and constant fold-change spacing (11.1%). (B) Clade-balanced 347-species proteome correlation across K = 3–16 confirming empirical centroids outperform linear and constant fold-change spacing across 14/14 architectures and approach the unconstrained 61-parameter ceiling ($\rho = 0.5489$) at K = 10.

#### S7.2 Continuous Curve Dimensionality (Degrees 1–8) and Log-Space Clustering Control

To quantify the intrinsic smoothness and effective dimensionality of the shared five-kingdom codon efficiency curve, we fit orthogonal Legendre polynomials of degree $d = 1$ through $d = 8$ to the natural log of all 305 rank-ordered empirical codon weights (5 kingdoms × 61 ranks) and measured out-of-kingdom generalization by holding out one full kingdom at a time (Table S7b). Across kingdoms, pairwise differences between individual rank-ordered curves set an irreducible RMS evolutionary variation floor of 0.1499 log-units (in-sample residual 0.1199). Degree-5 edges below that cross-kingdom RMS floor (LOKO RMS log-RMSE = 0.1486; mean per-clade LOKO log-RMSE = 0.1443, explaining 99.45% of log-weight variance; back-transformed $w = \exp(P_5)$ achieves $R^2 = 99.55\%$ in linear space, while a direct linear-space degree-5 fit reaches $R^2 = 99.89\%$; Table S7b), matching its peak clade-balanced 347-species proteome correlation ($\rho = 0.54666$) before higher degrees chase kingdom-specific residuals. Independently, an optimal 4-segment piecewise linear hinge fit in log-space places breakpoints near ranks [7, 52, 58] (RMSE = 0.0347, $R^2 = 99.68\%$), corroborating a low-dimensional smooth envelope spanning fast fine-tuning and slow bottleneck regimes.

As a methodological control on codon grouping, we also compared standard linear-space K-Means clustering (canonical pipeline) against clustering directly in log-weight space across K=6–12. Log-space K-Means systematically isolates extreme slow-tail outliers into the slowest bucket (mean 2.0 codons at K=9–11 and 1.4 at K=12 vs. 4.8 in linear-space K-Means at K=10) and yields lower clade-balanced proteome correlation at canonical K=10 ($\rho = 0.5455$ vs. 0.5465), confirming that grouping ≈4.8 slowest codons into Tier 10 stabilizes single-codon noise.

##### Table S7b. Continuous Polynomial Dimensionality Audit Across Degrees 1–8 vs. Cross-Kingdom Noise Floor

| Degree | Direct Linear $R^2$ (%) | Log $R^2$ (%) | In-Sample Log RMSE | LOKO Log RMSE | 347-sp Balanced $\rho$ |
| --- | --- | --- | --- | --- | --- |
| Deg 1 | 94.74% | 91.55% | 0.1798 | 0.2195 | 0.54237 |
| Deg 2 | 97.69% | 94.32% | 0.1473 | 0.1970 | 0.54168 |
| Deg 3 | 99.64% | 97.98% | 0.0879 | 0.1598 | 0.54549 |
| Deg 4 | 99.75% | 98.75% | 0.0693 | 0.1544 | 0.54606 |

| Degree | Direct Linear $R^2$ (%) | Log $R^2$ (%) | In-Sample Log RMSE | LOKO Log RMSE | 347-sp Balanced $\rho$ |
| --- | --- | --- | --- | --- | --- |
| **Deg 5** | **99.89%** | **99.45%** | **0.0459** | **0.1486** | **0.54666** |
| Deg 6 | 99.89% | 99.71% | 0.0334 | 0.1473 | 0.54650 |
| Deg 7 | 99.89% | 99.82% | 0.0266 | 0.1473 | — |
| Deg 8 | 99.90% | 99.85% | 0.0236 | 0.1476 | — |

Orthogonal polynomial fits to all 305 empirical log-weights across degrees $d = 1–8$. Irreducible cross-kingdom leave-one-kingdom-out (LOKO) RMS variation floor = 0.1499 log-units (in-sample residual floor = 0.1199). Degree 5 (highlighted) edges below that RMS generalization floor (0.1486; mean per-clade LOKO log-RMSE = 0.1443 matching main text §3.3.1) and peaks on 347-species proteome prediction ($\rho = 0.54666$); 347-species correlations evaluated up to the degree-6 stability check; Direct Linear $R^2$ (%) reports direct linear-space Legendre fits to $w$ (back-transformed $\exp(P_5)$ from the log-space fit achieves 99.55% linear $R^2$).

#### S8. Canonical Gearbox Weights and Multi-K Selection Audit (Tables S8a–S8d)

The full canonical $K = 10$ gearbox weight schedule and the complete multi-metric $K = 6–14$ evaluation tables summarized in Main Table 4 and Main Figures 3–5 are archived below (Tables S8a–S8d).

##### Table S8a. Canonical K = 10 Universal Gearbox Weights and Logarithmic Bottleneck Share (N = 200 Bootstrap)

| Tier | Weight ($w_i$, Median) | Bootstrap SD | Linear Step ($\Delta w$) | Share of Log Penalty (%) |
| --- | --- | --- | --- | --- |
| **T1** | **0.9661** | **±0.0023** | **— (Highest)** | **—** |
| T2 | 0.8449 | ±0.0026 | −0.121 | 5.6% |
| T3 | 0.6914 | ±0.0025 | −0.153 | 8.4% |
| T4 | 0.5879 | ±0.0029 | −0.104 | 6.8% |
| T5 | 0.4871 | ±0.0050 | −0.101 | 7.9% |
| T6 | 0.4110 | ±0.0036 | −0.076 | 7.1% |
| T7 | 0.3372 | ±0.0040 | −0.074 | 8.3% |
| T8 | 0.2628 | ±0.0033 | −0.074 | 10.5% |
| T9 | 0.1891 | ±0.0049 | −0.074 | 13.8% |
| **T10** | **0.0892** | **±0.0057** | **−0.100** | **31.5%** |

Median and standard deviation (SD) of universal efficiency weights across N=200 clade-stratified bootstrap replicates for canonical K=10, initialized from empirical five-kingdom cluster centroids and polished freely within [0.001, 1.0] without pinning Tier 1 (Main Methods §2.2; exact 4-decimal medians range from 0.9661 to 0.0892, 10.83× total span; visualized in Main Figures 3B, 4, and 5A). Linear Step ($\Delta w$) reports the arithmetic difference between adjacent tiers; Share of Log Penalty (%) reports each step's percentage contribution to the total logarithmic efficiency penalty across the gearbox, highlighting Tier 10 (31.5%) and the final three steps (T7→T10; 55.8%).

##### Table S8b. Candidate Tier Architecture Sweep Across K = 6–14 (Curve Fidelity, Bootstrap Stability, and Dynamic Range)

| K | Defect Rate (%) | Tightest Boundary Gap | Min Cohen's d | Log-Curve $R^2$ (%) | Cross-Kingdom Error | OOB Bal $\rho$ / r | Slowest Tier (Span) |
| --- | --- | --- | --- | --- | --- | --- | --- |
| K=6 | 0.0% | +0.028 (T3-T4) | 13.02 | 89.7% | 0.216 | 0.5429/0.5521 | 0.127 (7.43×) |
| K=7 | 0.0% | +0.022 (T4-T5) | 14.93 | 92.4% | 0.183 | 0.5446/0.5539 | 0.107 (8.77×) |
| K=8 | 0.0% | +0.049 (T5-T6) | 22.14 | 93.5% | 0.168 | 0.5459/0.5554 | 0.100 (9.39×) |
| K=9 | 0.0% | +0.039 (T5-T6) | 26.36 | 94.7% | 0.152 | 0.5463/0.5554 | 0.092 (10.37×) |
| **K=10** | **0.0%** | **+0.014 (T7-T8)** | **16.72** | **95.3%** | **0.144** | **0.5470/0.5560** | **0.089 (10.83×)** |
| K=11 | 0.5% | −0.027 (T8-T9) | 10.39 | 94.4% | 0.157 | 0.5464/0.5552 | 0.090 (10.77×) |

| K | Defect Rate (%) | Tightest Boundary Gap | Min Cohen's d | Log-Curve $R^2$ (%) | Cross-Kingdom Error | OOB Bal $\rho$ / $r$ | Slowest Tier (Span) |
|---|---|---|---|---|---|---|---|
| K=12 | 3.0% | −0.010 (T9-T10) | 7.15 | 94.2% | 0.158 | 0.5466/0.5552 | 0.089 (11.03×) |
| K=13 | 0.5% | −0.002 (T10-T11) | 8.34 | 93.9% | 0.160 | 0.5468/0.5555 | 0.077 (12.79×) |
| K=14 | 0.5% | −0.002 (T4-T5) | 6.08 | 94.4% | 0.154 | 0.5472/0.5559 | 0.077 (12.87×) |

Complete multi-criterion comparison across N=200 strictly paired bootstrap replicates per candidate tier count K=6 through K=14 (summarized in Main Table 4 and Main Figure 4). Defect Rate (%) reports the percentage of bootstrap replicates exhibiting any adjacent-tier range overlap, median overlap, or rank inversion (0.0% at K=6–10; 0.5% at K=11, 13, and 14; 3.0% at K=12). Tightest Boundary Gap reports the smallest minimum-minus-maximum margin separating adjacent tier weight distributions across the 200 replicates (positive values denote clean non-overlapping gaps; negative values denote overlap), and Min Cohen's d reaches 16.72 at K=10 while Log-Curve $R^2$ peaks at 95.3% and Cross-Kingdom Log Error reaches its minimum of 0.144. Log-Curve $R^2$ (%) and Cross-Kingdom Error measure how accurately each universal K-tier model reproduces the five kingdoms' empirical centroid log-weight curves. Slowest Tier (Span) lists $w_K$ and the $w_1/w_K$ dynamic ratio. Canonical K=10 is highlighted.

##### Table S8c. Isoacceptor Family Completeness Check Across K = 6–14 (% of 21 Families Resolved)

| K | All Clades | Bacteria | Fungi | Archaea | Metazoa | Plants |
|---|---|---|---|---|---|---|
| K=6 | 83.8% | 76% | 95% | 76% | 81% | 90% |
| K=7 | 85.7% | 81% | 95% | 76% | 81% | 95% |
| K=8 | 85.7% | 76% | 95% | 81% | 81% | 95% |
| K=9 | 88.6% | 81% | 95% | 90% | 81% | 95% |
| **K=10** | **88.6%** | **86%** | **95%** | **86%** | **81%** | **95%** |
| K=11 | 88.6% | 81% | 95% | 90% | 81% | 95% |
| K=12 | 90.5% | 86% | 100% | 90% | 81% | 95% |
| K=13 | 89.5% | 81% | 100% | 90% | 81% | 95% |
| K=14 | 92.4% | 86% | 100% | 95% | 81% | 100% |

Percentage of the 21 codon-box-level isoacceptor families within each kingdom whose synonymous codons occupy at least two distinct efficiency tiers across K=6 through K=14. The 21 families comprise 15 standard degenerate boxes plus the separate 4-codon and 2-codon sub-families of Leucine, Serine, and Arginine (excluding single-codon AUG and UGG). All Clades reports the mean across all five kingdoms (105 clade-by-family combinations), confirming 88.6% (93/105) completeness at canonical K=10 (highlighted; summarized in Main Table 4).

##### Table S8d. Cross-Kingdom Agreement and Dispersion Across K = 6–14

| K | ICC(2,1) | ICC(3,1) | Krippendorff's $\alpha$ | Mean Lin's CCC | Min Pairwise CCC | Mean Tier SD | Max Clade SD (Raw) |
|---|---|---|---|---|---|---|---|
| K=6 | 0.9789 | 0.9865 | 0.9756 | 0.9766 | 0.9484 | 0.0414 | 0.0866 |
| K=7 | 0.9914 | 0.9931 | 0.9903 | 0.9903 | 0.9739 | 0.0241 | 0.0631 |
| K=8 | 0.9907 | 0.9944 | 0.9896 | 0.9898 | 0.9692 | 0.0251 | 0.0631 |
| K=9 | 0.9798 | 0.9865 | 0.9778 | 0.9776 | 0.9419 | 0.0359 | 0.0891 |
| **K=10** | **0.9898** | **0.9925** | **0.9888** | **0.9890** | **0.9798** | **0.0277** | **0.0482** |
| K=11 | 0.9771 | 0.9860 | 0.9753 | 0.9761 | 0.9505 | 0.0388 | 0.0643 |
| K=12 | 0.9731 | 0.9848 | 0.9711 | 0.9722 | 0.9439 | 0.0415 | 0.0735 |
| K=13 | 0.9794 | 0.9856 | 0.9780 | 0.9779 | 0.9518 | 0.0376 | 0.0738 |
| K=14 | 0.9718 | 0.9869 | 0.9700 | 0.9706 | 0.9349 | 0.0448 | 0.0738 |

Inter-rater concordance and dispersion metrics comparing independently clustered five-kingdom range-normalized centroid profiles across K=6 through K=14 (Main Methods §2.4). ICC(2,1) measures absolute agreement, ICC(3,1) measures consistency, Krippendorff's $\alpha$ measures interval reliability, Mean and Min Lin's CCC summarize all 10 pairwise kingdom comparisons, Mean Tier SD quantifies across-kingdom standard deviation after range normalization, and Max Clade SD measures dispersion across raw empirical centroids. Canonical K=10 is highlighted (summarized in Main Table 4).
